# Modulation of NOD2 Activation through Structural Modifications of Muramyl Dipeptide

**DOI:** 10.64898/2026.12.07.771232

**Authors:** Karl L. Ocius, Liora Wittle, Mahendra D. Chordia, Carly Van Wagoner, Timothy N. J. Bullock, Marcos M. Pires

## Abstract

Nucleotide-binding oligomerization domain-containing protein 2 (NOD2) is a central innate immune sensor of bacterial peptidoglycan, essential for maintaining intestinal homeostasis and shaping adaptive immunity. Alongside its established roles in vaccine adjuvancy and cancer immunotherapy, the localization of NOD2 and its peptidoglycan ligands to the central nervous system has broadened the range of disorders in which NOD2 pharmacology may be relevant. However, the therapeutic use of muramyl dipeptide (MDP), the minimal natural NOD2 agonist, is constrained by unfavorable pharmacological properties and rapid systemic clearance. A high-throughput screen of a 25,260-compound diversity library against a NOD2 reporter line yielded 72 modestly active hits, none approaching the potency of MDP. We therefore turned to structural modification of the MDP scaffold itself. We then developed a modular chemical library that integrates carbohydrate hydroxyl acylation, peptide esterification, cysteine-enabled dimerization, and ProTide-based phosphate masking to systematically tune NOD2 agonism. Lipophilic masking of MurNAc hydroxyl groups and structural modification of the *iso*-D-Glu residue modulated NOD2 agonist activity, with the resulting compounds exhibiting distinct effects on NF-κB signaling and immune responses, particularly during co-stimulation with LPS. Together, these analogs define a framework for tuning the potency and immune output of NOD2 agonists.

## INTRODUCTION

Nucleotide-binding oligomerization domain (NOD)-like receptors (NLRs) are among the most well-defined pattern recognition receptors (PRRs) and are pivotal for microbial sensing and immune activation.^1, 2^ Several NLRs are highly expressed in intestinal epithelial and immune cells, where they detect damage-associated molecular patterns (DAMPs) and pathogen-associated molecular patterns (PAMPs). Recognition of these molecular motifs triggers signaling cascades that coordinate host defense and preserve tolerance to commensal microbiota.^1, 3–5^ Beyond their canonical roles in innate immune sensing, a subset of NLRs uses microbial cues to shape adaptive immune priming and to maintain mucosal homeostasis.^6–9^

Among NLRs, nucleotide-binding oligomerization domain–containing protein 2 (NOD2) has emerged as a prototypical cytosolic sensor of bacterial peptidoglycan (PG).^4^ NOD2 recognizes PG fragments, including muramyl dipeptide (MDP), the minimal bioactive motif (**Fig. 1a**).^1, 10, 11^ MDP consists of the carbohydrate *N*-acetylmuramic acid (MurNAc), whose lactoyl group is linked to a dipeptide composed of L-alanine and D-isoglutamine. MDP is liberated from the cell wall during peptidoglycan turnover, cell division, and lysis.^12, 13^ Once released, it enters epithelial and immune cells *via* multiple pathways including passive diffusion and endocytosis.^14, 15^ In the cytosol, phosphorylation of MDP at the C6 position of MurNAc by host *N*-acetylglucosamine kinase (NAGK) is required for engagement of the C-terminal leucine-rich repeat (LRR) domain of NOD2, initiating the conformational transitions that underpin receptor oligomerization and RIPK2-mediated signal transduction.^16^ The resulting NF-κB and MAPK signaling cascades induce production of cytokines including IL-6, IL-10, IL-18, IL-23, and TNF-α, together with chemokines such as IL-8 (CXCL8).^1, 17, 18^ Together, these mediators support defense against bacterial infection, regulate the gut microbiota, and maintain intestinal homeostasis.^1, 5^

**Figure 1.**
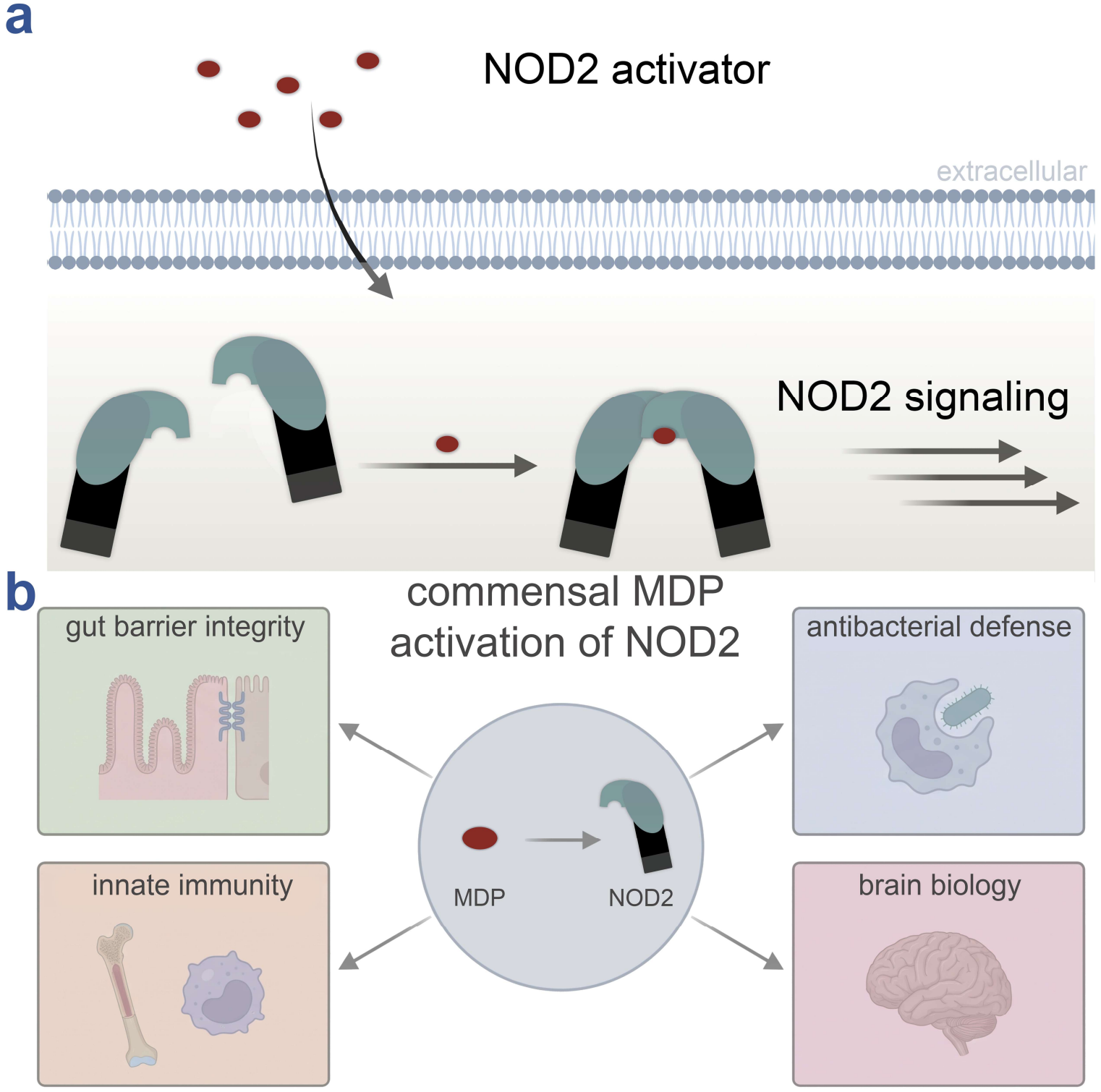
NOD2 senses a cytosolic bacterial cell wall fragment and coordinates host physiology across tissues. (**a**) A NOD2 activator crosses the plasma membrane into the cytosol, where it binds NOD2. Ligand binding promotes NOD2 self-association into an active complex, which triggers downstream signaling. (**b**) Muramyl dipeptide (MDP) from commensal bacteria activates NOD2, and NOD2 signaling contributes to gut barrier integrity, antibacterial defense, innate immune memory, and brain biology.

NOD2 signaling driven by commensal MDP extends beyond acute pathogen defense to include innate immune memory and neural signaling (**Fig. 1b**). Mutations in NOD2 are associated with inflammatory bowel disease (IBD),^19–22^ autoinflammatory disorders,^23^ and cancer progression.^24^ This genetic spectrum reflects the dual role of NOD2 as an immune sentinel and a therapeutic target. Controlled pharmacological activation of NOD2 has shown therapeutic promise across diverse disease settings. It enhances immune checkpoint blockade in cancer immunotherapy,^25–28^ promotes growth in malnourished mice through increased levels of insulin-like growth factor-1 (IGF-1),^29^ modulates and dampens intestinal inflammation,^30–33^ and strengthens host defense against bacterial and viral pathogens.^34–36^ Moreover, the detection of NOD2 expression in the brain, together with the localization of PG fragments to the nervous tissue, further supports a role for PG as a signaling mediator linking the gut microbiome to the brain.^37–40^

Herein, we first sought structurally distinct, non-carbohydrate NOD2 agonists with more tractable physicochemical properties than MDP via an unbiased high-throughput screen (HTS) of a 25,260-compound diversity library. While this screen identified 72 active hits, none approached the potency of MDP. Accordingly, we sought an alternative strategy and developed masked MDP analogs that enhance cytosolic delivery and undergo intracellular enzymatic unmasking. The strategy combines MurNAc acylation to modulate hydrophobicity and potentially membrane permeability, targeted peptide modifications to reduce solvent hydrogen bonding, cysteine-enabled dimerization to probe multivalent NOD2 engagement, and phosphoramidate chemistry to deliver a phosphorylated analog into cells. By systematically varying both the carbohydrate and peptide moieties, we assessed the impact of these modifications on both NOD2 activity and the activation of the immune system. Collectively, this work provides a modular framework for developing NOD2 agonists with improved pharmacological properties and potential application in vaccine adjuvants, cancer immunotherapy, and microbiota-directed interventions.

## RESULTS AND DISCUSSION

### Identification of NOD2 Activators by High-Throughput Screening

To search for NOD2 agonist chemotypes without constraining the search to the muramyl scaffold, we screened a 25,260-compound diversity library in the HEK-Blue NOD2 reporter line. Cells were dispensed onto 384-well assay-ready plates preloaded with individual compounds, with 320 library compounds per plate. Every plate included MDP as the positive control and DMSO as the negative control. The library was screened in duplicate, with each replicate run as a single batch of approximately 79 plates dispensed from one cell passage within roughly two hours to limit drift in cell state across plates. NF-κB-driven SEAP activity was read at 655 nm after treatment, and activity was expressed as the percent increase in absorbance over the DMSO wells on the same plate. The screen performed well against standard quality metrics. The signal-to-background ratio, defined as the MDP response divided by the DMSO response, averaged 7.4 across all assay plates, and the average Z′ factor was 0.81, above the value of 0.7 conventionally taken to indicate an excellent and robust assay (**Fig. S1**). The median absolute deviation (MAD) of the DMSO control wells was below 2% and the MAD across all 25,260 compound wells was 7.2%. Both metrics held steady from plate to plate, indicating that differences in signal reflected compound activity rather than assay variability.

We set the hit threshold at ten times the compound MAD, requiring a greater than 72% increase in signal over DMSO. Ninety-one compounds cleared this threshold, a hit rate of 0.36%. Of these, 72 exceeded the threshold in both replicates and were classified as active, whereas 19 cleared it in only one replicate because of a failed compound transfer and were classified as inconclusive (**Fig. S2**). Activity among the 72 active molecules spanned a narrow range, from 76% to 341% above DMSO, and the eight most active compounds fell between 236% and 341% (**Table S1**). The MDP control present on every plate produced a 643% increase over DMSO, while the most active library compound, BRD-K54506607, reached 341% at 10 µM. None of the 72 active molecules matched the MDP control, and the best of them achieved roughly half the MDP response at ten times the concentration (**Fig. 2a**). The hits are low-molecular-weight, lead-like structures that conform broadly to Lipinski guidelines and bear little resemblance to the carbohydrate-peptide scaffold of MDP (**Fig. 2b**). Most combine a nitrogen-rich heteroaromatic core, such as pyrazole, triazolopyridazine, pyrimidine, quinazoline or pyridopyrazine, with a saturated amine heterocycle, including piperidine, pyrrolidine, azepane, and thiazolidine, linked through amide or sulfonamide bonds. Polarity spans a wide range across the set, from the dicarboxylic acid BRD-A74921345 to the largely aliphatic, lipophilic BRD-A41320361. Because each compound was tested at a single concentration, these values report response at 10 µM rather than potency. Even so, the most active hit reached only about half the MDP signal at ten times the MDP concentration.

**Figure 2.**
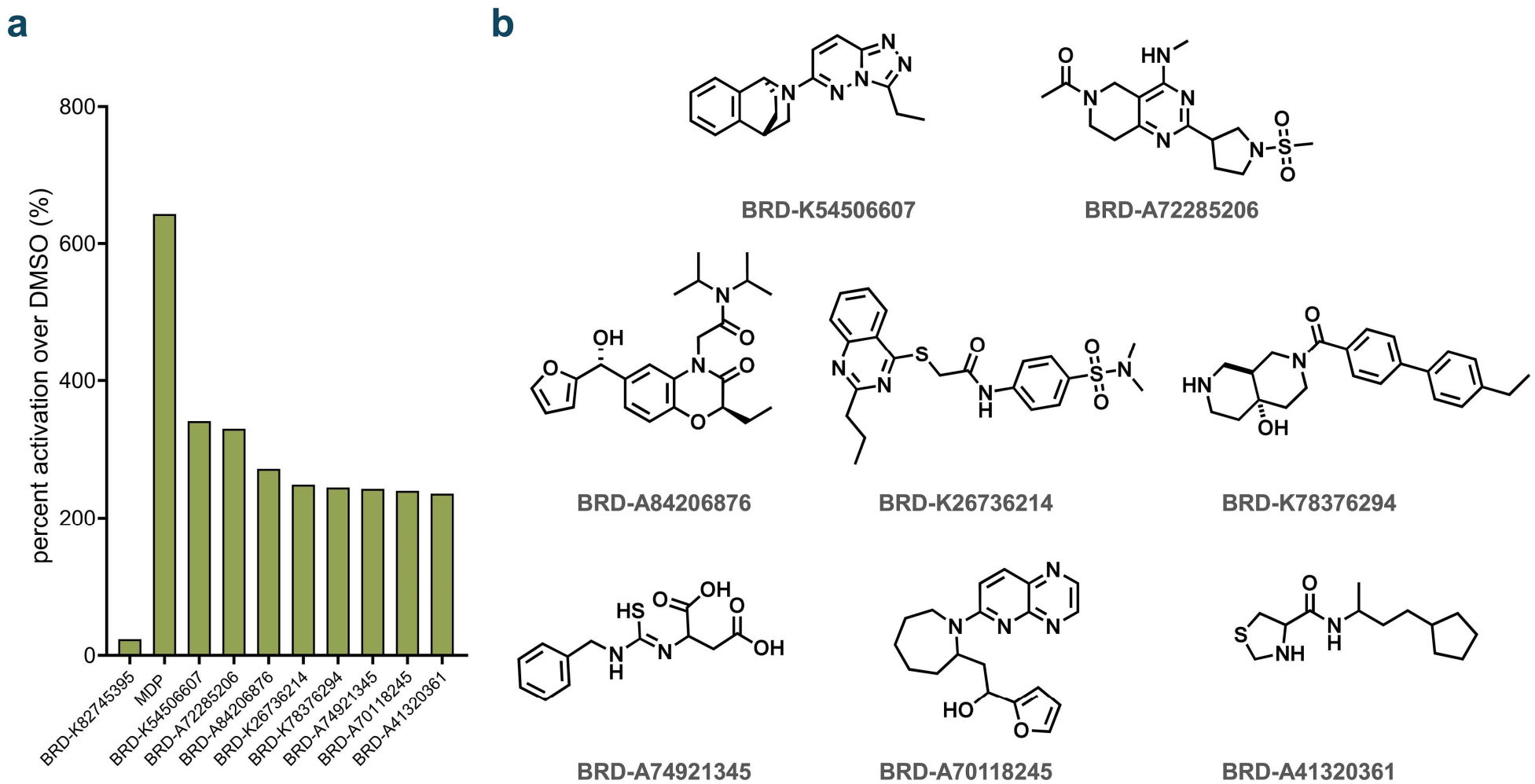
A high-throughput screen identifies small molecules that activate NOD2 reporter signaling. (**a**) Top hits from the primary screen, ranked by percent activation over the DMSO vehicle control. MDP is included as a positive control. (**b**) Chemical structures of the hit compounds from panel **a**.

### Lipophilic Muramyl Dipeptide Analogs Potentiate NOD2 Activation

The lack of a potent small molecule agonist from the screen motivated a pivot to the design of MDP analogs with improved pharmacological properties while retaining agonism. The identification of MDP as the minimal NOD2 ligand established the receptor as a druggable target and provided the starting point for synthetic agonist development.^41^ However, clinical use of MDP is limited by poor oral bioavailability, rapid systemic clearance, and dose-limiting pyrogenicity, which necessitates parenteral administration and often provokes systemic inflammation.^41–43^ Early studies modified the MurNAc carbohydrate, frequently through single hydroxyl substitutions that were shown to improve metabolic stability and uptake.^41^ Meanwhile, on the peptide side, amino acid substitutions and additions of hydrophobic groups led to the development of analogs with more favorable pharmacokinetic properties than MDP that progressed to clinical trials and even clinical applications.^41^ Notably, romurtide, the first MDP analog approved for clinical practice, incorporates an Nε-stearoylated lysine residue at the *C*-terminus of the peptide stem of MDP (**Fig. 3a**), a structural modification associated with potent immunomodulatory activity and clinical efficacy in the management of chemotherapy-associated leukopenia.^44^ Additionally, mifamurtide (muramyl tripeptide phosphatidylethanolamine, MTP-PE) and murabutide, which harbor lipophilic modifications that improved membrane permeability and prolong systemic exposure relative to MDP, have advanced to clinical trials, further supporting the translational potential of NOD2-targeted immunomodulators (**Fig. 3a**).^41, 45^ Most reported NOD2 agonists retain the canonical MDP core, reflecting the presumed importance of the MurNAc scaffold for receptor activation,^41^ even though several analogs remain active despite partial modification or complete replacement of the carbohydrate, indicating greater structural tolerance than previously assumed.^17, 46–49^ We therefore reasoned that acylation of these hydroxyls, rather than their replacement, could enhance intracellular delivery while leaving the recognition motif intact (**Fig. 3b**).

**Figure 3.**
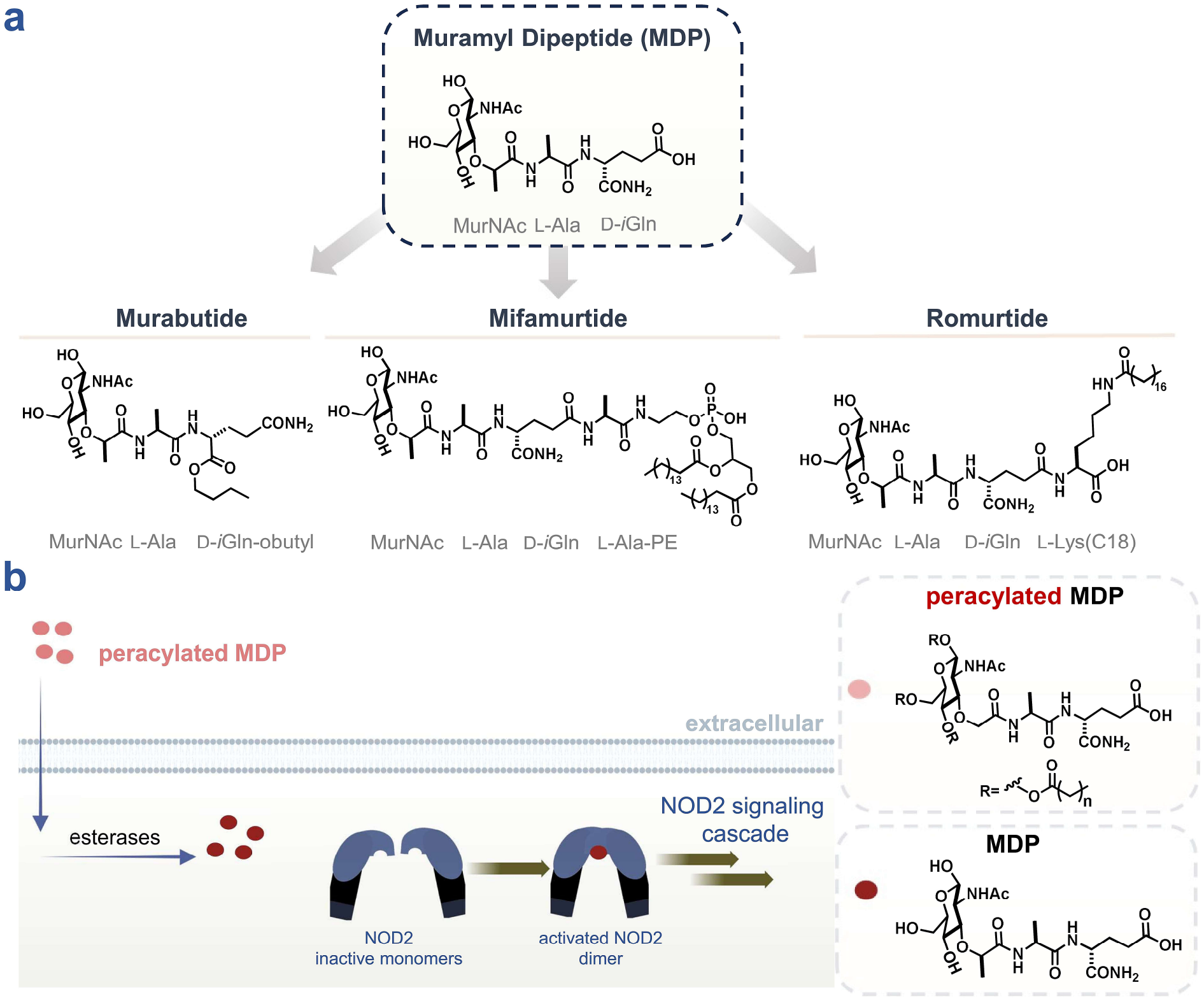
(**a**) Structure of muramyl dipeptide (MDP), the minimal PG fragment recognized by NOD2. Three MDP derivatives that have reached clinical use or clinical evaluation are shown. (**b**) Prodrug logic of peracylated MDP. The acylation of polar groups is designed to promote cellular uptake. Cytosolic esterases hydrolyze the acyl esters and release unmodified MDP, which binds the NOD2 leucine-rich repeat domain.

Esterification of alcohol or carboxyl groups is a common prodrug strategy that transiently increases lipophilicity to promote cellular uptake, after which intracellular esterases hydrolyze the ester to release the active pharmacophore *in cellulo*.^50, 51,52^ Peracylation of carbohydrate hydroxyl groups is widely used in glycobiology, particularly in metabolic glycan labeling, to enhance membrane permeability and cytosolic delivery by increasing lipophilicity.^53–59^ For example, acylation of all alcohols of *N*-acetylmannosamine (ManNAc) markedly increases diffusion across the plasma membrane and incorporation into downstream biosynthetic pathways following esterase-mediated deacylation.^60, 61^ Mammalian esterases are routinely exploited to unmask prodrugs bearing lipophilic ester groups, releasing the active species once the molecule has crossed the plasma membrane.^62–64^ We hypothesized that peracylated MDP analogs would exhibit improved passive membrane permeability and undergo intracellular esterase-mediated deprotection, thereby increasing cytosolic MDP delivery and enhancing NOD2 activation. Accordingly, we prepared MDP derivatives **AcMDP**, **ValMDP**, and **HepMDP** bearing acetyl, valeryl, and heptanoyl groups on all four hydroxyls of MurNAc, respectively (**Fig. 4a**).

**Figure 4.**
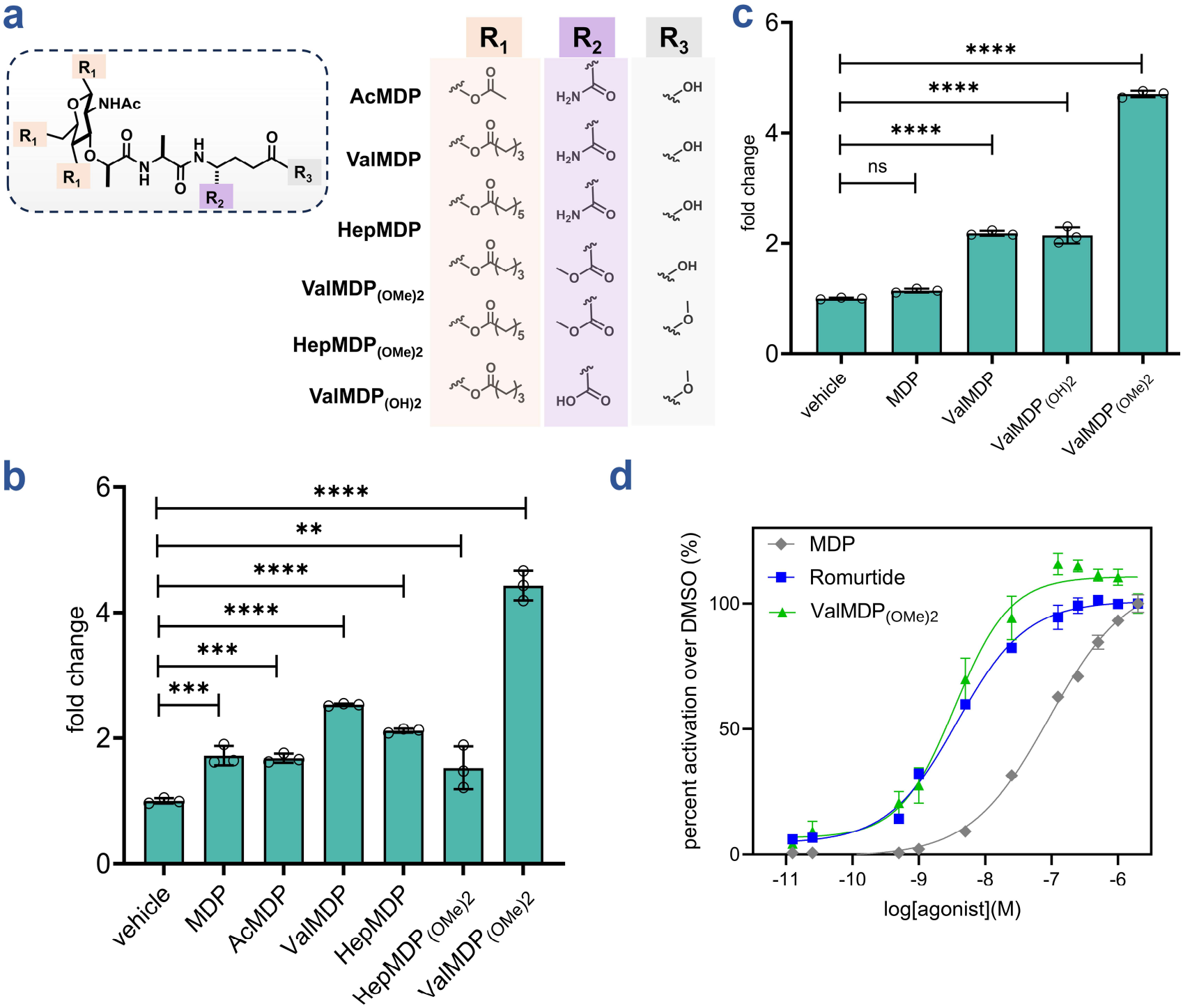
(**a**) Library of MDP analogs used in this part of the study. (**b**) Screening of the MDP-inspired NOD2 agonist. To differentially assess NOD2 activity, HEK-Blue cells were treated with each compound including MDP at 0.01 μM from a DMSO stock for 16 h in triplicate. The analysis was performed by measuring the absorbance of each well at 655 nm. Fold change calculated by compound absorbance average over the vehicle background. p values determined by one-way ANOVA (**** *p* < 0.0001). (**c**) Assessment of the contribution of methylation of the carboxylate groups within the *iso*-D-glutamic acid residue. Upon entry into the cells, esterases catalyze the unmasking of **ValMDP_(OMe)2_** to generate **ValMDP_(OH)2_**. As such, we synthesized this molecule and assessed its NOD2 activation capabilities in comparison to the other **ValMDP** analogs. HEK-Blue cells were treated with each compound including MDP at 0.01 μM from a DMSO stock for 16 h in triplicate. The analysis was performed by measuring the absorbance of each well at 655 nm. Fold change calculated by compound absorbance/average background. p values determined by one-way ANOVA (**** *p* < 0.0001). (**d**) Half-maximal effective concentrations (EC_50_) of **ValMDP_(OMe)2_** in comparison to MDP and romurtide.

We quantified NOD2 activity of the synthesized analogs using the NOD2-HEK-Blue NF-κB reporter cell line, which expresses human NOD2. NOD2 activation in these cells triggers NF-κB signaling, driving expression of secreted embryonic alkaline phosphatase (SEAP), which is released into the culture medium where it hydrolyzes a chromogenic substrate to produce a quantifiable colorimetric signal. This well-validated system is compatible with UV–vis spectrophotometry and has been widely applied to monitor NOD2 activity in response to diverse agonist chemotypes.^41, 49^ HEK-Blue NOD2 cells were treated with each analog for 16 h, and NF-κB activation was quantified spectrophotometrically. At 1 μM, most analogs approached signal saturation; therefore, subsequent analyses were performed at 0.01 μM to resolve differences in potency (**Fig. 4b, S3**). Acetylation of the hydroxyls of MurNAc (**AcMDP**) did not enhance NOD2 activation relative to MDP; similar observations were made when we acetylated the hydroxyls of MurNAc within the more potent NOD2 agonist romurtide (**Fig. S4**). The valeryl and heptanoyl derivatives (**ValMDP** and **HepMDP**) were significantly more potent than MDP, suggesting that these modifications may increase the cytosolic delivery of MDP for NOD2 activation (**Fig. 4b**).

Previous reports demonstrated improved NOD2 activation and immunostimulatory profiles upon esterification of the second amino acid residue within the peptide.^41, 65–68^ We therefore swapped the amidated *iso*-D-glutamine of MDP with *iso*-D-glutamic acid dimethyl ester, masking both anionic carboxylates and increasing hydrophobicity, to give **ValMDP_(OMe)2_** and **HepMDP_(OMe)2_** (**Fig. 4a**). **ValMDP_(OMe)2_** emerged as the most potent analog of the series, outperforming **HepMDP_(OMe)2_** (**Fig. 4b**). These results revealed that agonist activity does not simply scale monotonically with acyl chain length, potentially reflecting solubility limits or slower enzymatic cleavage of longer heptanoyl chains. Given the marked increase in activity of **ValMDP_(OMe)2_**, we sought to isolate the contribution of the peptide methyl esters. We therefore synthesized and evaluated **ValMDP_(OH)2_** alongside the other valeryl-modified analogs. While **ValMDP_(OH)2_** exhibited activity comparable to **ValMDP**, it was significantly less potent than **ValMDP_(OMe)2_**, suggesting that masking both anionic carboxylates enhances membrane permeation and cytosolic delivery (**Fig. 4c**), though a direct contribution of the intact esters to receptor engagement cannot be excluded. Such an increase in activity does not rule out the contribution of the esters to receptor engagement.

Romurtide contains an Nε-stearoylated lysine that contributes significantly to its increased NOD2 activity and has been used clinically to treat chemotherapy- and radiotherapy-induced leukopenia by promoting cytokine secretion and accelerating the recovery of neutrophils and platelets.^69–71^ Co-administration with IFN-β promoted the maturation of dendritic cells and inhibited melanoma, an effect not observed with MDP and one that further distinguishes the immunomodulatory activity of romurtide from that of the parent compound.^45, 72^ Given its clinical use and improved potency, we compared its activity to our best analog. **ValMDP_(OMe)2_** (EC_50_ 3.45 nM) activated NOD2 more potently than MDP (EC_50_ 122 nM) and to a similar extent as romurtide (EC_50_ 3.75 nM) (**Fig. 4d**). These findings indicate that while short-chain acyl masking of MurNAc hydroxyls does not significantly enhance NOD2 activity, combining medium-chain hydroxyl acylation with peptide carboxylate esterification yields an analog with potency matching that of romurtide.

### Dimerization of NOD2 agonist Impairs activity

NOD2 activation involves dimerization of the receptor for transduction of the signaling cascade; we reasoned that ligand dimerization could stabilize higher-order receptor assemblies and potentiate downstream signaling.^73, 74^ Consistent with this concept, dimerization of an MDP analog in which glucose replaced MurNAc was reported to stimulate macrophages more potently than the corresponding monomer.^75^ As such, we incorporated a cysteine residue at the *C*-terminus of MDP to enable controlled dimerization via thioether linkages with a bis-electrophilic linker, mimicking multivalent ligand clustering (**Fig. S5**).^76^ Evaluation of **MTP_bis_** at 1 µM showed a significant loss in signal compared to MDP, while analysis at 0.01 µM yielded only background signal (**Fig. S3, S6**), indicating that dimerization impairs NOD2 activation. **MTP_bis_** contains six free hydroxyls across its two MurNAc moieties that can hydrogen-bond with bulk water, potentially imposing a high desolvation penalty that limits passive membrane entry. We reasoned that peracetylation of these hydroxyls would increase hydrophobicity and reduce this desolvation penalty. Indeed, **AcMTP_bis_** restored activity to the level of monomeric MDP (**Fig. S6**), confirming that desolvation limits the cellular activity of unmasked **MTP_bis_**, though dimerization itself does not confer cooperative potency gains. These results suggest that dimerization alone is insufficient for increase of NOD2 activity necessitating acetylation of the MurNAc hydroxyls for signal comparable to that of MDP.

### ProTide masking of MDP-6-phosphate for Delivery of phosphorylated NOD2 Agonist

NOD2 activation by MDP was recently shown to necessitate intracellular phosphorylation of MDP at the C6 hydroxyl group of its MurNAc moiety by *N*-acetylglucosamine kinase (NAGK), forming MDP6P.^16, 77, 78^ NAGK, a hexokinase that catalyzes the ATP-dependent phosphorylation of N-acetylglucosamine (GlcNAc) at its C6 hydroxyl to generate GlcNAc-6-phosphate in both prokaryotic and eukaryotic systems, is required for MDP’s immunostimulatory activity.^16, 77, 79, 80^ This is evidenced by the lack of NOD2 activation in cells deficient of NAGK, whereas exogenously supplied MDP6P restored activation. ^16, 77^ MDP6P is, however, poorly membrane-permeable because of its anionic phosphate. As such, its delivery into cells for understanding of the molecular picture behind NOD2 activity has required membrane-permeabilizing or lipid-based delivery methods, such as digitonin or lipofectamine, which perturb the plasma membrane integrity and cellular homeostasis and may complicate interpretation.^16, 77, 81^ Moreover, the intracellular fate of MDP after uptake remains incompletely defined; MDP6P generated after cellular entry can be dephosphorylated by endogenous phosphatases, raising the question of whether MDP6P acts as a transient metabolic intermediate or the direct receptor-binding agonist.^78^ Disentangling this sequence (cellular entry, phosphorylation, and potential dephosphorylation) requires delivering chemically defined MDP6P intracellularly without perturbing membrane integrity.

To this end, we used a phosphoramidate (ProTide) strategy, a lipophilic, enzyme-labile masking strategy that enables passive membrane diffusion of a protected phosphate followed by intracellular unmasking to release the active monophosphate (**Fig. 5a**).^82^ This strategy has previously been applied to deliver GlcNAc monophosphate intracellularly.^83, 84^ The **proMDP6P** analog was synthesized by MurNAc esterification, selective benzylidene deprotection, installation of the protected phosphate at C6, hydrogenolysis, and peptide coupling (**Scheme S1**). **proMDP6P** (EC_50_ 163 nM) activated NOD2 with potency comparable to native MDP (**Fig. 5b-c**), indicating efficient intracellular unmasking of the phosphoramidate prodrug without overcoming a rate-limiting phosphorylation barrier in this reporter line. Although MDP exhibited slight inter-assay variation in EC_50_ across separate experiments, these values fall well within the variability reported in the literature.^41^ Importantly, this analog enables the delivery of a masked phosphate without membrane-disrupting agents, providing a means to interrogate downstream signaling pathways governing NOD2 activity. Thus, **proMDP6P** provides a complementary approach to explore the molecular events connecting intracellular MDP phosphorylation with downstream NOD2 signaling.

**Figure 5.**
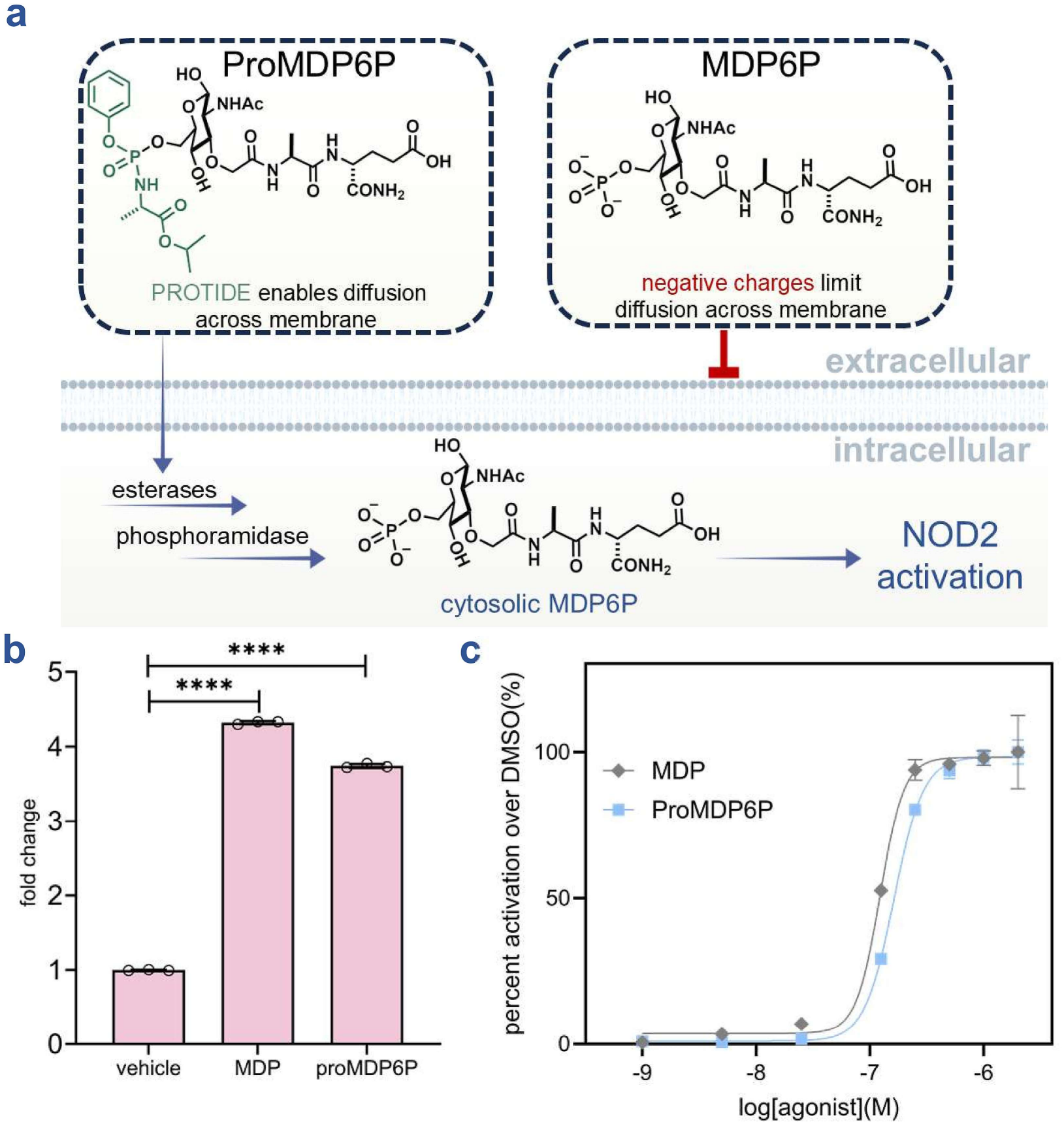
A ProTide prodrug delivers a phosphorylated MDP analog intracellularly to activate NOD2. (**a**) Schematic of proMDP6P. A phosphate group protected as a ProTide ester is conjugated to the C-6 hydroxyl of MurNAc; charge masking permits passive diffusion across the plasma membrane, whereas the unmasked phosphorylated analog (MDP6P) is membrane-impermeant and enters cells only in the presence of detergent. Upon cellular entry, cytosolic esterases and phosphoramidases sequentially unmask the phosphate, delivering MDP6P in situ and enabling a detergent-free mechanistic investigation of NOD2 signaling. (**b**) NOD2 activation by proMDP6P compared with MDP. HEK-Blue cells were treated with 1 µM compound diluted from DMSO stock for 16 h in triplicate. NOD2 activity was quantified by absorbance at 655 nm and expressed as fold change relative to average background. One-way ANOVA, **** p < 0.0001. **(c)** Concentration–response analysis. Cells were treated with a range of agonist concentrations for 16 h in triplicate, and NOD2 activity was measured as in (b). EC50 values of 122 nM (MDP) and 163 nM (proMDP6P) were determined.

### Cytokine Profiling and Comparative Immune Activation

Having identified a potent agonist using the HEK-Blue NOD2 cell line, we assessed the impact of these modifications on proinflammatory cytokine production in both murine bone marrow-derived macrophages (BMDM) and human THP-1 macrophages. NOD2 activation by MDP in primary macrophages and peripheral mononuclear cells induces secretion of multiple proinflammatory cytokines, including IL-6, TNF-α, IL-1β, and chemokines such as IL-8 (CXCL8).^17, 46, 47, 85^ Although MDP is the primary ligand for these responses, modified PG fragments elicit different degrees of NOD2 activation and cytokine output.^11, 86–88^ For example, native *N*-glycolylated MDP, a feature of mycobacterial PG, showed enhanced activity in vitro and in vivo,^86^ and the disaccharide PG fragment (GMTP) enhanced proinflammatory cytokine gene expression relative to MDP and *N*-glycolylated MDP in THP-1 cells.^85^ Because **ValMDP_(OMe)2_** showed enhanced NOD2 activity in HEK-Blue cells, we evaluated its effect on cytokine and chemokine release in PMA-differentiated human THP-1 macrophages and primary murine BMDMs. Accordingly, we used LUMINEX multiplex immunoassays to compare the levels of immune mediators released from THP-1 macrophages (**Fig. 6a, S7**) and BMDMs (**Fig. 6b**) stimulated with **ValMDP_(OMe)2_** or MDP.

**Figure 6.**
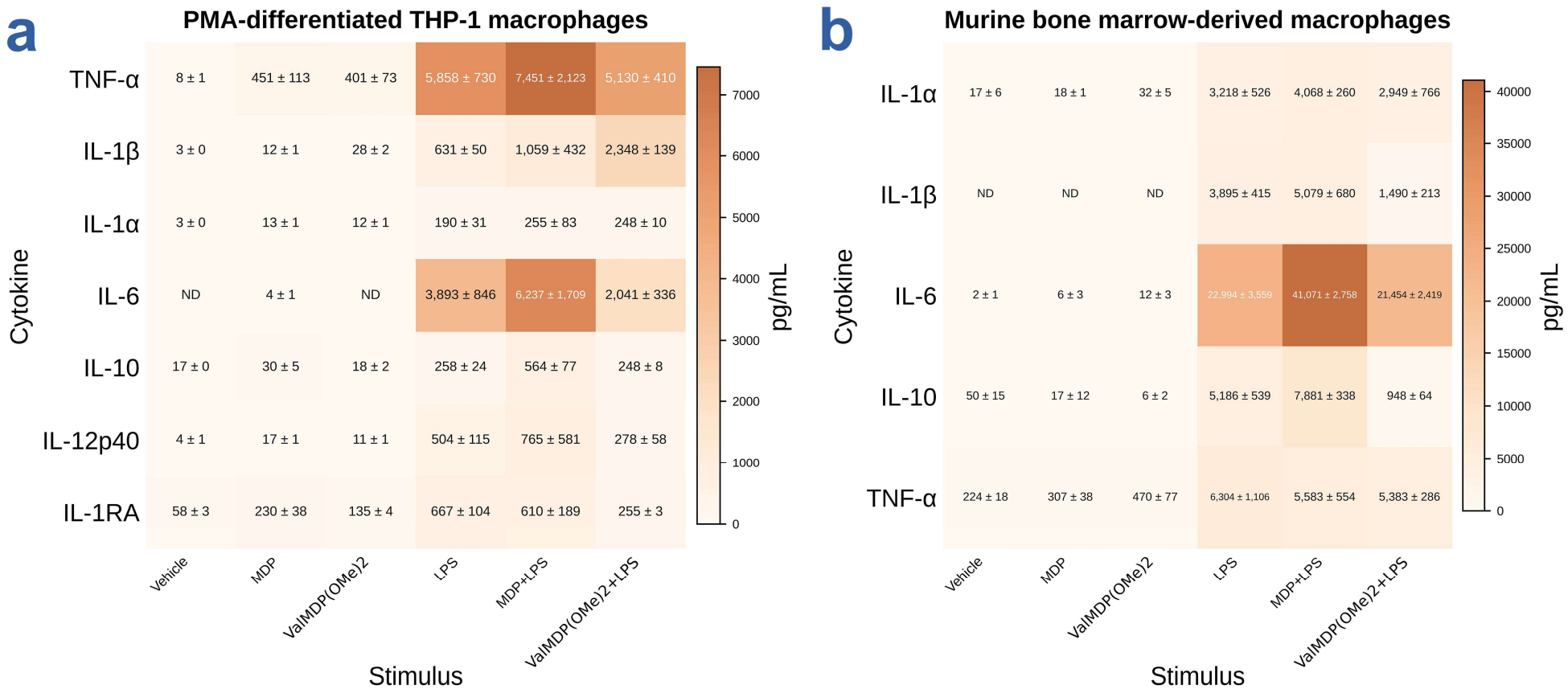
Cytokine secretion in response to **ValMDP(OMe)2** compared with MDP. PMA-differentiated THP-1 macrophages (**a**) and murine bone marrow-derived macrophages (BMDMs) (**b**) were treated with MDP or **ValMDP(OMe)2** (50 µM each) in the absence or presence of LPS (10 ng/mL) for 18 h. Cytokine concentrations in culture supernatants were quantified in triplicate using a Luminex multiplex assay. Values represent mean ± standard deviation (pg/mL); ND, not detected.

In THP-1 macrophages, both compounds induced secretion of canonical NOD2-dependent immune mediators, notably MIP-1α (CCL3), IP-10 (CXCL10), and IL-8, to comparable levels, together with a modest increase in TNF-α and IL-1β, consistent with NOD2 activation (**Fig. 6a, S7**). Notably, **ValMDP_(OMe)2_** and MDP produced overlapping but non-identical output profiles as indicated by a markedly weaker MCP-1 (CCL2) produced by **ValMDP_(OMe)2_**, indicating that these structural modifications reshape the qualitative cytokine and chemokine profile rather than uniformly amplifying NOD2 signaling (**Fig. 6a, S7**). In BMDMs, both agonists induced modest cytokine secretion when applied alone, a hallmark of NOD2 activation in various immune cells.^18, 46, 89^ Nonetheless, **ValMDP_(OMe)2_** elicited significantly higher TNF-α and IL-1β than MDP with a similar trend for IL-6 (**Fig. 6b**). These differences reinforce that structural modifications to the MDP scaffold tune the magnitude of downstream innate immune responses in a cell-type-dependent manner.

### Effects of Modified MDP on Cytokine and Chemokine Production During TLR4 Stimulation

NOD2 activation potentiates Toll-like receptor 4 (TLR4) responses to lipopolysaccharide (LPS), amplifying NF-κB signaling and cytokine production in immune cells.^86, 90–93^ In macrophages and dendritic cells, co-stimulation of both receptors regulates intestinal inflammation in mice.^90^ This cooperative crosstalk between cytosolic and membrane-bound pattern-recognition receptors is increasingly recognized as a critical determinant of innate immune amplification and therapeutic immunomodulation.^90^ We therefore evaluated how **ValMDP_(OMe)2_** modulates macrophage responses during combinatorial stimulation with LPS. Co-treatment of PMA-differentiated THP-1 macrophages with MDP and LPS potentiated the TLR4 response, elevating IL-6, TNF-α, and IL-1β production, confirming established NOD2–TLR4 synergy (**Fig. 6a, S7**). In striking contrast, **ValMDP_(OMe)2_** suppressed this canonical potentiation: apart from IL-1β, most proinflammatory cytokines were attenuated relative to both LPS alone and LPS plus MDP (**Fig. 6a**). Moreover, the attenuation was also observed across various chemokines. Apart from IP-10, which was potentiated beyond the other two conditions, the other chemokines showed attenuation most notably with MCP-1, a chemokine associated with the recruitment of monocytes and macrophages (**Fig. S7**).^94^ The same divergence was observed in primary BMDMs where **ValMDP_(OMe)2_** did not potentiate the immune response but rather attenuated it to levels below that of cells treated with LPS alone (**Fig. 6b**).

The conservation of this phenotype across human and murine macrophages indicates that TLR4 attenuation is an intrinsic property of **ValMDP_(OMe)2_**, likely driven by signal-strength-dependent NOD2–TLR4 crosstalk. Previous studies have established that sustained or high-intensity NOD2 activation induces a tolerance phenotype in macrophages that selectively dampens TLR-driven inflammatory cytokine production, reflecting the dual role of NOD2 as both a positive and negative regulator of TLR signaling.^95–98^ Consistent with this mechanism, systemic MDP administration has been shown to attenuate multi-TLR inflammation and protect mice against experimental colitis.^30^ Thus, the enhanced potency of **ValMDP_(OMe)2_** in reporter assays is reconciled with its suppressive profile during LPS co-stimulation: accelerated cytosolic delivery and stronger initial NOD2 engagement likely trigger negative-feedback tolerance pathways that restrain TLR4-driven inflammation. Thus, it is possible that the increase in cytosolic delivery of MDP because of our masking strategy may trigger the tolerance-associated pathway. These results position **ValMDP_(OMe)2_** as an interesting analog for further investigating the regulatory mechanisms governing the crosstalk between TLR and NLR signaling.

Together, these findings indicate that structural modifications at the carbohydrate and peptide moieties of the MDP scaffold tune both the magnitude and the qualitative profile of NOD2-dependent immune responses. Esterification of the carbohydrate hydroxyl and peptide carboxylate groups increases scaffold lipophilicity, preserving canonical single-agent NOD2 cytokine induction while inverting the response to LPS co-stimulation. Notably, **ValMDP_(OMe)2_** redirects the inflammatory response toward IL-1β and IP-10 production in THP-1 cells while attenuating several other LPS-induced inflammatory mediators in THP-1 and BMDMs. These findings reveal that enhanced NOD2 agonist potency may not translate simply into amplified inflammatory responses but can instead produce distinct immunomodulatory outcomes.

## CONCLUSION

In summary, we report a high-throughput screen that identified several small-molecule NOD2 agonists; however, because their activity fell well below that of muramyl dipeptide (MDP), we refocused on rational structural modification of the parent MDP scaffold. We generated a modular series of MDP analogs integrating MurNAc hydroxyl acylation, peptide esterification, covalent dimerization, and ProTide phosphate masking. Guided by established structure–activity relationships and recent insights into NAGK-dependent MDP phosphorylation, we systematically tuned the lipophilicity and charge state of the scaffold to modulate intracellular delivery and receptor engagement.

Across reporter assays, esterification of the MurNAc hydroxyl groups and *iso*-D-Glu carboxylates significantly enhanced NOD2-dependent NF-κB activation. **ValMDP_(OMe)2_** emerged as a lead compound, demonstrating greater potency relative to MDP, as reflected in lower EC_50_ values. Notably, increasing acyl chain length did not produce a proportional increase in activity, suggesting that the relationship between chemical masking and NOD2 agonist potency may depend on the structural context of the modifications. These findings underscore the potential of transient chemical masking as a strategy to modulate the cellular delivery of MDP, while preserving its capacity for NOD2 activation.

Importantly, structural modifications not only influenced the magnitude of NOD2-dependent immune activation but also the qualitative profile of downstream cytokine and chemokine responses. **ValMDP_(OMe)2_** displayed a distinct immune profile during TLR4 co-stimulation, attenuating several LPS-induced immune mediators despite its enhanced potency in HEK-Blue NOD2 reporter assays. These findings highlight the context-dependent nature of NOD2-mediated immune responses and suggest that chemical optimization of MDP can influence the interplay between cytosolic and membrane-associated innate immune signaling pathways. Covalent dimerization, in the absence of additional hydroxyl masking, was associated with diminished NOD2 activity, highlighting the importance of molecular architecture in designing MDP-based agonists. Finally, incorporation of a C6 ProTide motif enabled the delivery of a masked phosphorylated MDP derivative without the use of membrane-disrupting agents, providing a chemical tool for further investigating intracellular MDP processing and NOD2 activation. Together, this work establishes a modular chemical framework for tuning NOD2 agonist potency, intracellular delivery, and downstream immune polarization. By demonstrating that targeted prodrug masking and scaffold modifications alter both the magnitude and qualitative profile of innate immune activation, these findings expand the chemical toolkit for interrogating NOD2 biology and developing next-generation immunomodulators.

## STATISTICAL ANALYSIS

Unless otherwise specified, statistical analysis was conducted using GraphPad Prism 9.5. Experiments were conducted in triplicate, and significant experiments were repeated at least twice. One-way ANOVA was used to calculate statistical significance. Error bars represent standard deviation.

## SUPPORTING INFORMATION

The Supporting Information contains additional figures illustrating experimental data, complete synthetic routes for peptide and small molecule preparation, full characterization data (HRMS, HPLC) for all synthesized compounds, and supplementary references cited in the methodology and discussion.

## ACKNOWLEDGEMENT

This study was supported by the NIH grant 1R01AI178975-01 (M.M.P.), R35GM124893 (M.M.P.), R01AI179080-01 (M.M.P.). The high-throughput screen was performed by Adam Skepner and Jaime Cheah at the Center for the Development of Therapeutics, Broad Institute of MIT and Harvard.

