## Supporting Information for "Modulation of NOD2 Activation through Structural Modifications of Muramyl Dipeptide"

* Corresponding author: mpires@virginia.edu

### TABLE OF CONTENTS

| | |
|---|---|
| **Supporting Figures & Table** | **S3-S9** |
| **Figure S1: Assay quality control during the primary screen of the 25,260-compound chemical diversity library** | S3 |
| **Figure S2: Primary screen of a chemically diverse library comprising 25,260 compounds** | S4 |
| **Table S1: Eight most active compounds from the 25,260-compound diversity screen** | S5 |
| **Figure S3: Evaluation of MDP-based NOD2 agonists at 1 µM** | S6 |
| **Figure S4: Impact of acetylation on Romurtide activity** | S7 |
| **Figure S5: Dimerization chemistry for the synthesis of MTP dimers** | S8 |
| **Figure S6: Impact of agonist dimerization on NOD2 activity** | S9 |
| **Figure S6: ValMDP(OMe)2 modulates chemokine release in human macrophages** | S10 |
| **Experimental Procedures** | **S10-S44** |
| **Materials** | S10-S11 |
| **Biological methods** | S12-S13 |
| **General Chemical synthesis** | S14-S17 |
| **Synthesis and characterization of molecules** | S17-S45 |
| **References** | **S46** |

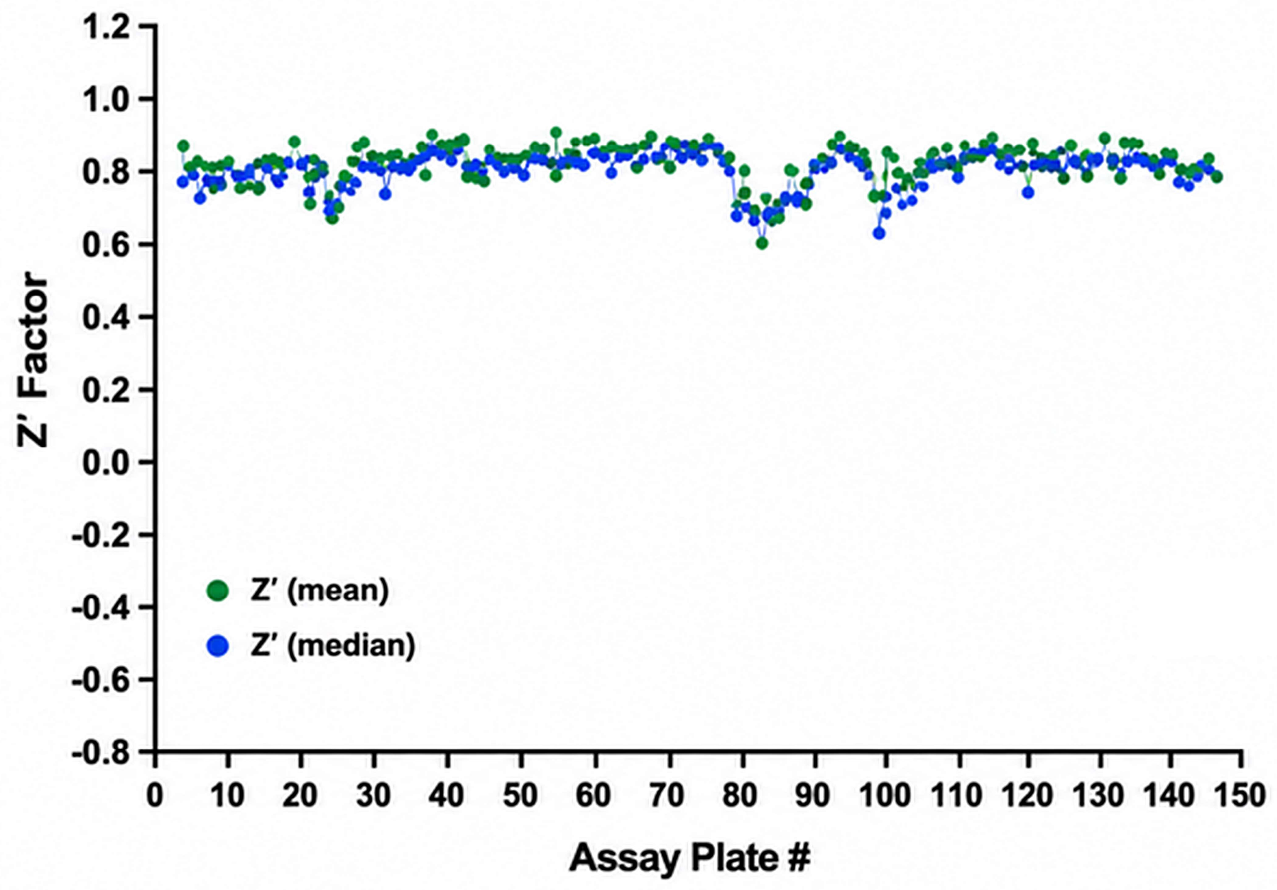

**Figure S1.** Assay quality control during the primary screen of the 25,260-compound chemical diversity library. $Z'$ factors were calculated for each 384-well plate from positive (1 µM MDP) and negative (0.1% DMSO) controls, using either the mean (green) or the median (blue) of the control distributions (equation at right). $Z'$ values were stable across all plates screened (mean $Z' = 0.81$; $Z' > 0.7$ is considered excellent), with no plate-to-plate drift over the course of the screen, supporting the robustness of the assay and the reliability of hit identification.

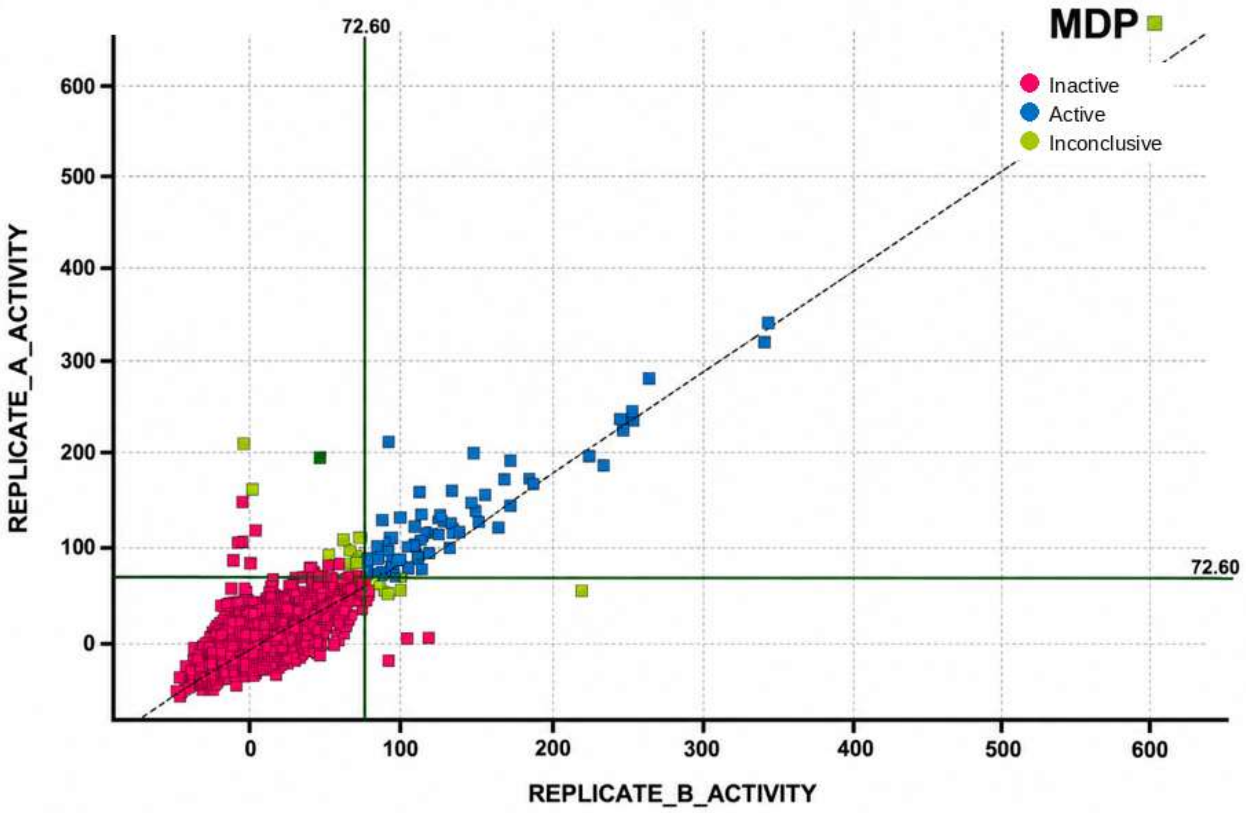

**Figure S2.** Primary screen of a chemically diverse library comprising 25,260 compounds. Compounds were tested at 10 µM in duplicate (replicate A vs. replicate B) in HEK-Blue NOD2 reporter cells; the dashed diagonal indicates perfect replicate agreement. Compounds were classified as inactive (pink; below the activity threshold, green lines, in both replicates), active (blue; above threshold in both replicates and reproducibly activating NOD2), or inconclusive (green; above threshold in only one replicate). MDP (muramyl dipeptide) was included as the positive control (green square, top right).

**Table S1**. Eight most active compounds from the 25,260-compound diversity screen, each tested at 10 µM, compared with the 1 µM MDP positive control. Activity is the percent increase in absorbance at 655 nm over the DMSO control wells on the same plate. Compounds were classified as active when both replicates exceeded the 72% hit threshold.

| Compound | Activity (% increase over DMSO) | Outcome |
| --- | --- | --- |
| BRD-K54506607 | 341 | Active |
| BRD-A72285206 | 330 | Active |
| BRD-A84206876 | 272 | Active |
| BRD-K26736214 | 249 | Active |
| BRD-K78376294 | 245 | Active |
| BRD-A74921345 | 243 | Active |
| BRD-A70118245 | 240 | Active |
| BRD-A41320361 | 236 | Active |
| MDP (1 µM) | 643 | Positive control |

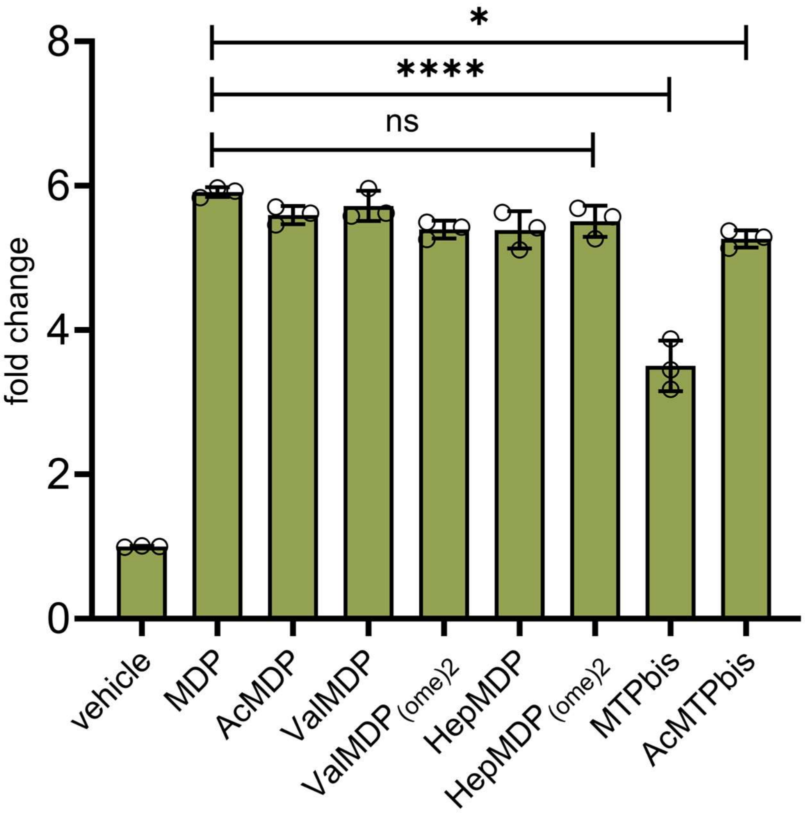

**Figure S3.** Evaluation of MDP-based NOD2 agonists at 1 μM. HEK-Blue NOD2 reporter cells were treated with MDP and the indicated MDP-based agonists (1 μM each; DMSO vehicle) for 16 h in triplicate. NOD2 activity was quantified by absorbance at 655 nm and expressed as percent activation over the DMSO vehicle control. Significance was determined by one-way ANOVA; **** $p < 0.0001$ relative to MDP.

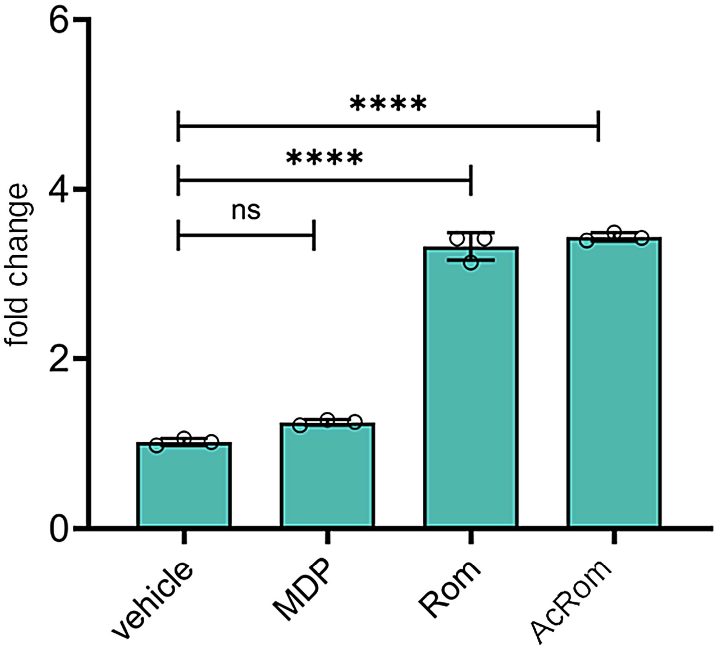

**Fig. S4.** Impact of acetylation on Romurtide activity. HEK-Blue NOD2 reporter cells were treated with vehicle (DMSO), Romurtide, Acetyl-Romurtide, or MDP (0.01 μM each) for 16 h in triplicate. NOD2 activity was quantified by absorbance at 655 nm and expressed as percent activation over the DMSO vehicle. Significance was determined by one-way ANOVA (**** $p < 0.0001$).

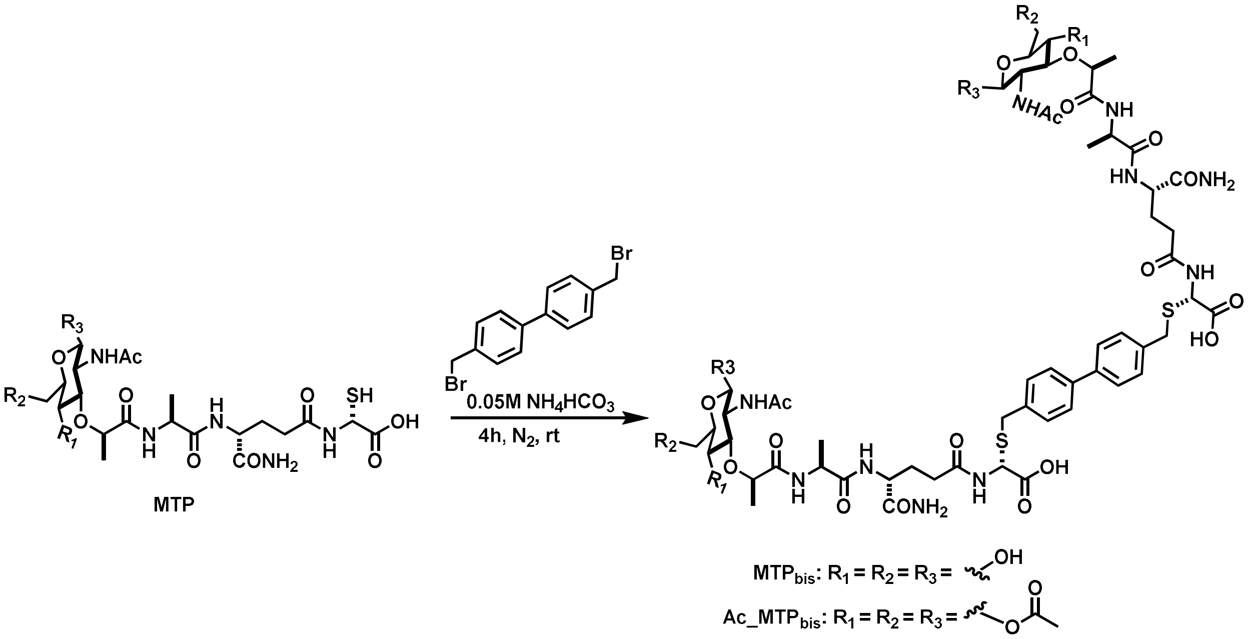

**Fig. S5.** Dimerization chemistry for the synthesis of MTP dimers. MTP peptides harboring a C-terminal cysteine residue were dissolved in $N_2$-degassed $H_2O/CH_3CN$ (1:1, v/v). $N_2$-degassed $NH_4HCO_3$ (0.5 M) was added to a final concentration of 0.05 M, and the reaction was stirred under $N_2$ for 4 h.

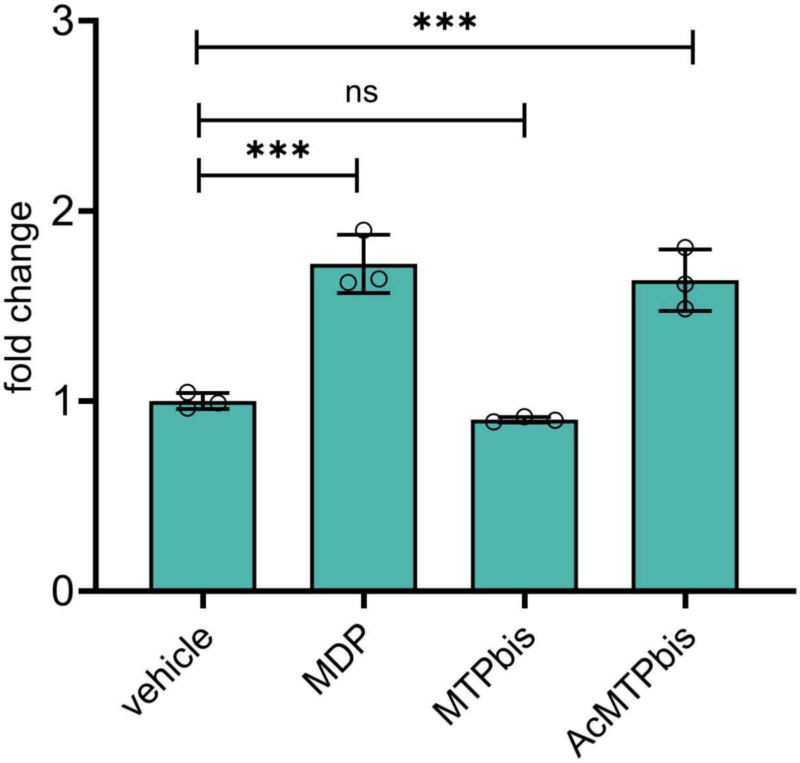

**Fig. S6.** Impact of agonist dimerization on NOD2 activity. HEK-Blue NOD2 reporter cells were treated with vehicle (DMSO), $\mathbf{MTP_{bis}}$, $\mathbf{AcMTP_{bis}}$, or MDP (0.01 μM each) for 16 h in triplicate. NOD2 activity was quantified by absorbance at 655 nm and expressed as percent activation over the DMSO vehicle. Significance was determined by one-way ANOVA (**** $p < 0.0001$).

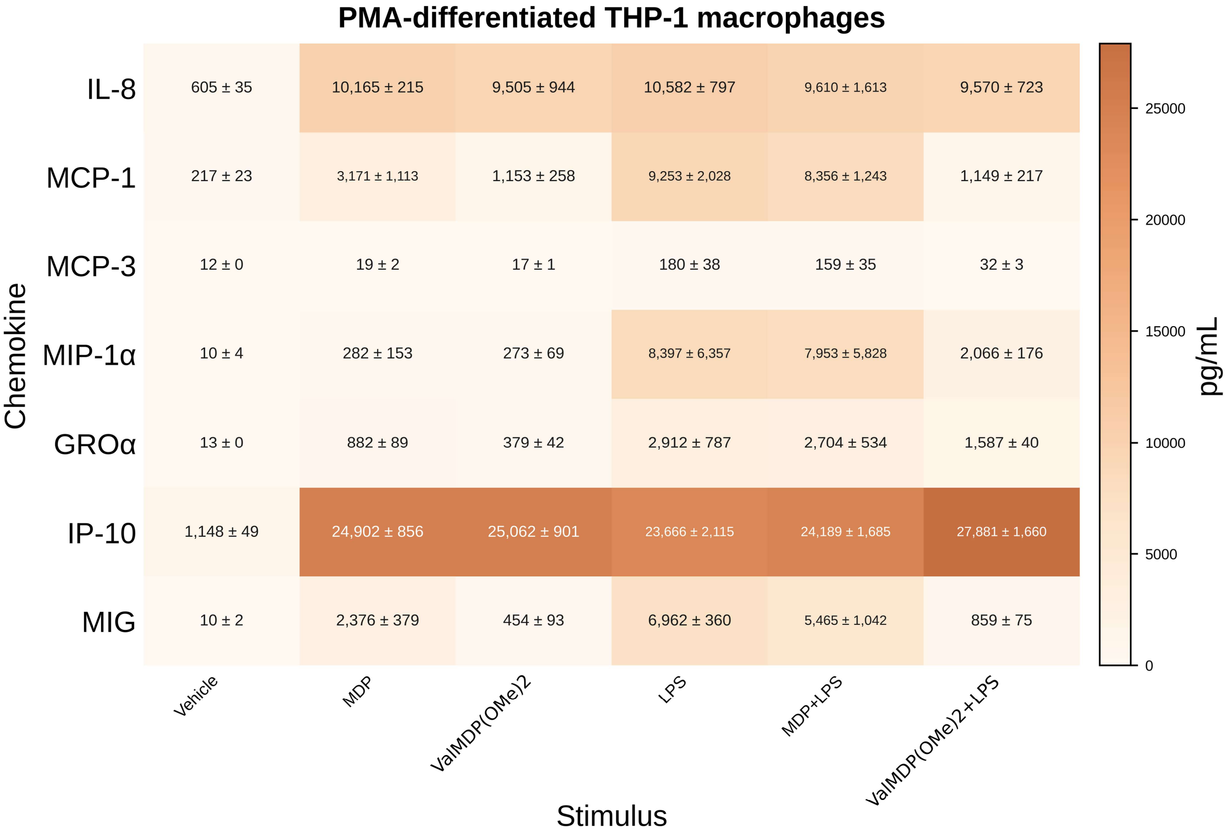

**Figure S7. ValMDP(OMe)2** modulates chemokine release in human macrophages. PMA-differentiated THP-1 macrophages were treated with vehicle (DMSO), MDP (50 µM), **ValMDP(OMe)2** (50 µM), LPS (10 ng/mL), MDP + LPS, or **ValMDP(OMe)2** + LPS for 18h. Chemokine concentrations in culture supernatants were quantified by Luminex multiplex immunoassay and are shown as mean ± SD of triplicate wells (pg/mL).

### Materials

#### General information about materials and instruments:

Chemicals, reagents, and solvents used for the synthesis were purchased from standard sources such as Sigma-Aldrich (St. Louis, MO, USA), Fisher Scientific (Hampton, NH, USA), VWR (Randor, PA, USA), and chemImpex (Wood Dale, IL, USA) unless otherwise specified. Chemicals and reagents were used as is after acquisition.

| Reagents | Vendors | Catalog # |
| --- | --- | --- |
| **2- Chlorotrityl Chloride resin (1.0-1.6 meq/g, 100-200mesh)** | Chem Impex | 03498 |
| **Fmoc-amino acids & coupling reagents** | Chem Impex | Variables |
| **N,N’-Diisopropylethylamine** | Millipore Sigma | 387649 |
| **Dichloromethane Anhydrous and ACS-grade** | Millipore Sigma | 270997, D65100 |
| **N,N-Dimethylformamide ACS-grade** | Thermofisher | 039117.M6 |
| **Piperidine** | Millipore Sigma | 104094 |
| **Trifluoroacetic acid reagent grade** | AK Scientific | J51721 |
| **Triisopropylsilane** | Chem Impex | 01966 |

| | | |
|---|---|---|
| **Methanol ACS-grade** | Millipore Sigma | 179337 |
| **Acetonitrile HPLC grade** | Millipore Sigma | 34851 |
| **Trifluoroacetic acid HPLC grade** | Millipore Sigma | 302031 |
| **Muramyl dipeptide** | Millipore Sigma | A9519 |
| **N-acetyl muramic acid** | Bachem | |
| **Ac-α-benzyl-4,6-O-benzylidene-muramic acid** | Aurumphamatech | B-2177 |
| **N-[(S)-(2,3,4,5,6-Pentafluorophenoxy)phenoxyphosphinyl]-L-alanine 1-methylethyl ester** | akScientific | J93417 |
| **4,4′-Bis(bromomethyl)biphenyl** | Millipore Sigma | 725919 |

### Biological Methods

#### Mammalian cell culture

Human HEK-Blue-NOD2 cells (InvivoGen, hkb-hnod2v2) were grown in DMEM (DMEM, Sigma Aldrich, D6429) supplemented with 10% fetal bovine serum (FBS) (Thermo Scientific, A5670801), and 1% penicillin/streptomycin (P/S, Sigma Aldrich, P4333). Cells were incubated at 37 $^oC$ with 5% $CO_2$.

#### HEK-Blue NOD2 Detection Assay

When HEK-Blue cells reached 80-90% confluency, they were removed from their flasks with gentle tapping, counted, and resuspended in HEK-Blue detection media. MDP analogues (see materials) were diluted sequentially from DMSO stocks into into HEK-Blue Detection media to obtain the desired final concentration while maintaining the concentration of DMSO at 0.1%. Cells were then plated at 50,000 cells/well on a 96-well plate and treated with compounds for 16h, incubating at 37 $^oC$ and 5% $CO_2$. Dose response curves were generated and fitted in GraphPad Prism 10.4. Data were normalized to the DMSO vehicle response and expressed as percent activation over DMSO, then fitted using nonlinear regression of log(agonist) vs the response (four parameters) model. Triplicates measurements at each of agonist concentrations were fitted as individual values; Bottom, Top, LogEC50, and HillSlope were unconstrained and fitted for each agonist independently. LogEC50 values are reported with 95% confidence intervals derived from the fit by Prism's profile-likelihood method.

For High throughput screening of the compound library, HEK-Blue NOD2 cells were seeded at 10,000 cells per well in 384-well plates, and the chemically diverse library of

25,260 compounds was screened in duplicate at a final concentration of 10 μM at the Broad Institute of MIT and Harvard using an automated high-throughput screening platform. Data was acquired at 655nm on a UV-Vis plate reader.

#### BMDM isolation and Luminex

Mouse BMDMs were derived from BM isolated from the femurs and tibias of 8- to 10-week-old C57BL/6J mice and cultured in RFHP10 media (RPMI 1640 supplemented with 10% heat-inactivated FBS, 10 mM *N*-2-hydroxyethylpiperazine-*N*′-2-ethanesulfonic acid, and 1% penicillin–streptomycin–L-glutamine) supplemented with 20 ng/mL of M-CSF for 10 days. The media was replaced with fresh RFHP10 supplemented with 20 ng/mL of M-CSF on day 5, and BMDMs were used from day 6-10. BMDMs were removed from their growth plates by scraping and resuspended in RFHP10 supplemented with M-CSF. Compounds were diluted sequentially to a concentration of 50 μM from DMSO stocks into RPMI while keeping the DMSO below 0.1%. The compounds were diluted sequentially from DMSO stocks into RPMI media. A fresh stock of LPS originating from *E. coli* was added at 10 ng/mL in relevant conditions. BMDMs were incubated with the respective compounds at 37 $^{o}C$ supplemented with 5% $CO_2$ over a period of approximately 18h. The media was removed and frozen at – 80 $^{o}C$ for storage. The media was thawed and sent off for Luminex to the UVA flow core.

#### THP1- cell culture, differentiation, and Luminex

The human monocytic leukemia cell line THP-1 (ATCC Cat. #TIB202) was cultured in Roswell Park Memorial Institute 1640 medium supplemented with 2 mM l-glutamine (RPMI 1640; Gibco Cat. #11875093), 10% fetal bovine serum (FBS) (Thermo Scientific), ) and 1% penicillin/streptomycin (P/S, Sigma Aldrich, P4333). To induce differentiation into macrophage-like cells, suspension THP-1 monocytes ($10^6$ cell/mL) were treated with 5 ng/mL phorbol 12-myristate 13-acetate (PMA; Sigma-Aldrich Cat. #P8139) in 12 well plates over 24h then the cells were allowed to recover in PMA-free media over 2 days.[1] Following the recovery, compounds were diluted sequentially to a concentration of 50 µM from DMSO stocks into RPMI while keeping the DMSO below 0.1%. For co-incubation conditions, a fresh stock of LPS from *E. coli* was diluted to 10ng/mL in media in relevant conditions. THP-1 were incubated with the respective compounds at 37 $^oC$ supplemented with 5% $CO_2$ over a period of approximately 18h period. The media was removed and frozen at – 80 $^oC$ for storage. The media was thawed and sent off for Luminex to the UVA flow core.

#### Statistical Analysis

Unless otherwise specified, statistical analysis was conducted using GraphPad Prism 9.5. Experiments were conducted in triplicate, and significant experiments were repeated at least twice. One-way ANOVA was used to calculate statistical significance. Error bars represent standard deviation.

#### General Chemical synthesis

##### Thin-Layer Chromatography

Thin-layer chromatography analyses for monitoring reaction progress were performed on aluminum backed thin layer silica gel plates (Merck F254); plates were developed in appropriate solvents mentioned in the individual reaction and were observed under UV lamp. Column chromatography on silica gel (Supelco, 60 Å, 230-400 mesh, 40-63 m particle size) was performed on a manually packed column with selected solvents for each individual sample.

#### HPLC

Preparative reverse phase HPLC purification was performed on instruments equipped with Waters 1525 pumps and 2489 UV/Visible Detector on a Phenomenex Luna 10 µm C8(2) 100 Å (250 x 21.2 mm) or C18 column 100 Å (250 x 21.2 mm) using a 5 to 100% linear gradient of methanol in H2O or MeCN in water each containing 0.1% TFA at 10 mL/min. The HPLC fractions of the desired compounds were first concentrated under reduced pressure using a rotary evaporator. The concentrated aqueous solutions were lyophilized with Labconco Freezone 4.5L lyophilizer (-84 $^{o}$C). The purity of the final compounds was ascertained by analytical HPLC using a Phenomenex Luna 5 µm C8(2) 100 Å (150 x 4.6 mm) on the same instrument; using gradient elution in $H_2O$/CH3CN or H2O/MeOH with 0.1% TFA in each solvent at 1 mL/min prior to its use in biological assays. Some of the compounds having amino function isolated from HPLC may have been in the trifluoroacetate salt form, and these were not neutralized prior to characterization by methods described below and were used as is for bioassays.

#### NMR

$^{1}$H and $^{13}$C-NMR spectra for final compounds and intermediates were acquired on a Varian 600MHz spectrophotometer. All NMR spectra were processed and analyzed using MestreNova software. Deuterated solvents were used as received from Cambridge Isotopes. Residual solvent signals from $CDCl_3$, $CD_3OD$, and DMSO-$d_6$ referenced to tetramethylsilane (TMS) were used as reference standards for defining chemical shifts. Chemical shifts are reported in $\delta$ ppm and coupling constants ($J$) are reported in Hertz [Hz].

#### Mass Spectrometry

Mass spectrometer for reaction completion monitoring or final product analysis was performed on Advion Expression® CMS mass spectrometer using standard ESI parameters for intermediates and final products. For the analysis of fragmentation-sensitive compounds, low fragmentation, and low energy setup were used. MALDI-TOF mass spectra were obtained for certain high molecular weight compounds on the Shimadzu MALDI-8020 instrument with α-Cyano-4-hydroxycinnamic acid (α-CHCA) matrix. The observed molecular weights for compounds were represented as m/z. Additional LCMS analyses were performed on a Shimadzu Prominence-*i* LCMS system equipped with an LC-2030C 3D liquid chromatograph, autosampler, and LCMS-2020 mass detector. Data analysis was performed with software associated with the instruments. High resolution electrospray ionization mass spectrometry (HRMS, ESI/MS) analyses were obtained in positive ion mode on an Agilent 6545B Q-TOF LC/MS equipped with 1260 Infinity II LC system with auto sampler and equipped with C18(2) column (Luna 5 µm 100Å 250 x 4.6 mm). The LCMS/MS data was processed with Mass Hunter software, and subsequent quantification was done with Q-Tof MS quantitative software.

#### General procedure for the solid-phase synthesis of peptides

Peptides were synthesized by standard Fmoc-based solid-phase synthesis (SPPS) using 2-chlorotrityl chloride (CTC) resin. Briefly, an appropriate amount of resin was added to a freshly dried 25 mL peptide synthesis vessel, followed by the first amino acid (1.1 eq) and N,N-Diisopropylethylamine (DIEA, 4.4 eq) in anhydrous dichloromethane (DCM, 5mL). This was followed by shaking at room temperature for 1h. The resin was then washed with methanol (CH3OH) and dichloromethane (DCM) three times. After the last wash, 3 equiv of the next amino acid was added along with 3 equiv. of ethyl cyanohydroxyiminoacetate (OxymaPure) and 3 equiv. of N, N’-Diisopropylcarbodiimide (DIC). The mixture was shaken at room temperature for 2 h, then washed with CH3OH/DCM. The remainder of the amino acids were subsequently coupled in a similar fashion. Finally, peptides were cleaved from the resin using a TFA/TIPS/H2O cocktail (95:2.5:2.5, v/v/v) with shaking at room temperature for 2 h. The solution was filtered and concentrated by blowing $N_2$ on it prior to precipitation by the addition of cold ether to yield a crude solid peptide. Crude peptides were resuspended in starting conditions and purified by reverse-phase preparative high-performance liquid chromatography (RP-HPLC) as mentioned previously.

**Scheme S1. Synthesis of ProMDP6P**

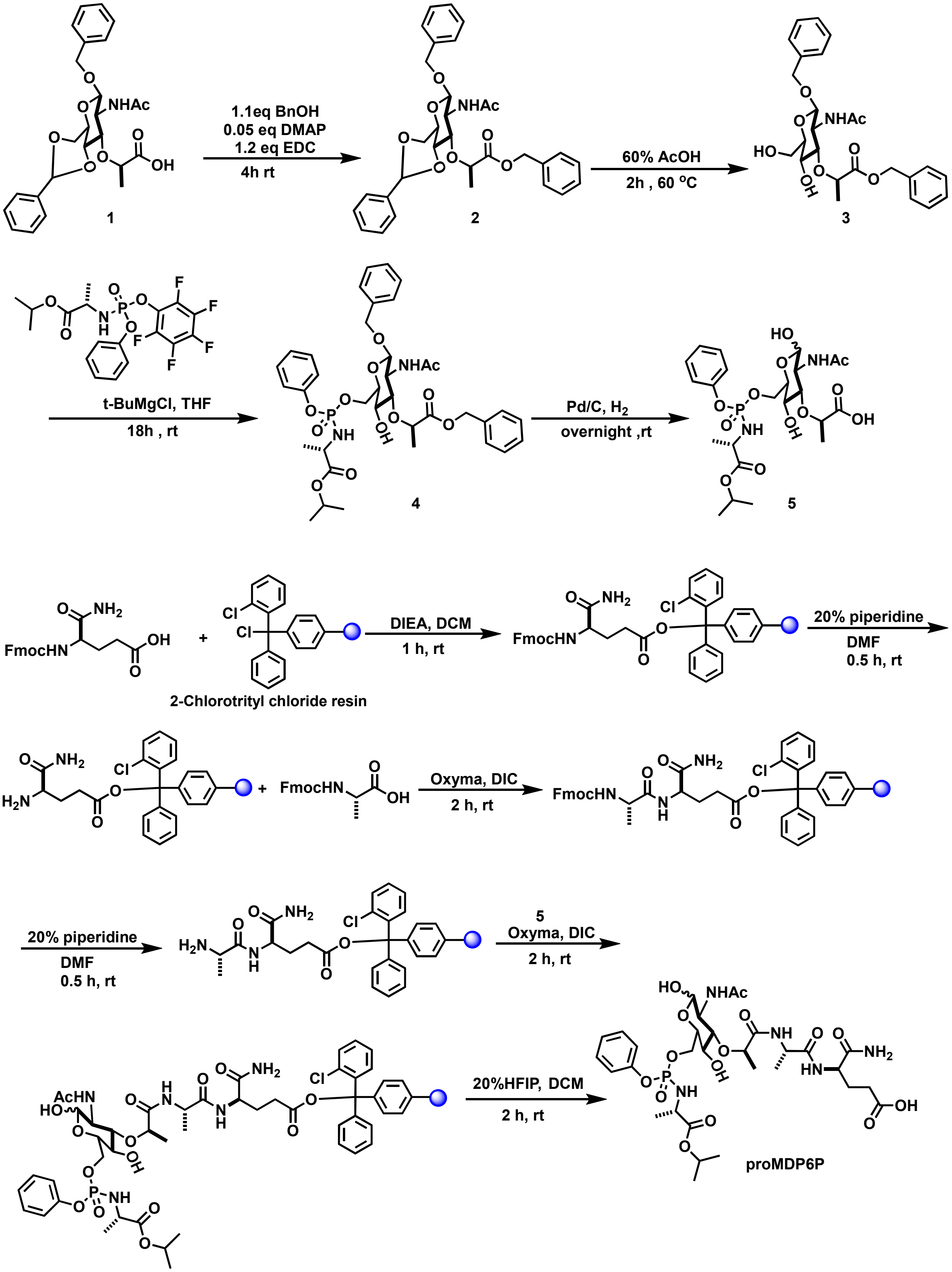

1.1eq BnOH
0.05 eq DMAP
1.2 eq EDC
4h rt
60% AcOH
2h , 60 °C
1
2
3
t-BuMgCl, THF
18h , rt
Pd/C, $H_2$
overnight ,rt
4
5
DIEA, DCM
1 h, rt
2-Chlorotrityl chloride resin
20% piperidine
DMF
0.5 h, rt
Oxyma, DIC
2 h, rt
20% piperidine
DMF
0.5 h, rt
5
Oxyma, DIC
2 h, rt
20%HFIP, DCM
2 h, rt
proMDP6P

#### Synthesis of benzyl ester of Ac-α-benzyl-4,6-O-benzylidene-muramic acid

Ac-α-benzyl-4,6-O-benzylidene-muramic acid (1.1 g, 2.331 mmol) (**1**) was reacted with benzyl alcohol (1.1 eq), 4-dimethylaminopyridine, DMAP, (0.05 eq), and 1-ethyl-3-(3-dimethylaminopropyl)carbodiimide, EDC, (1.1eq) in anhydrous dichloromethane (DCM) at room temperature for 4h. Completion of the reaction was ensured by Thin Layer chromatography (TLC) and ESI-MS. Upon completion, 5 mL of water was added and the reaction mixture was extracted with EtOAc (15mL). The organic layer was separated, dried over $Na_2SO_4$, and concentrated under reduced pressure. The residue was purified by silica gel chromatography, eluted with ethyl acetate (EtOAc): hexane (60:40). The homogenous fractions were combined and concentrated in vacuo to obtain compound **2** as a solid (85%).

ESI-MS$[M+Na]^+$ : 584.4 calculated: 584.2

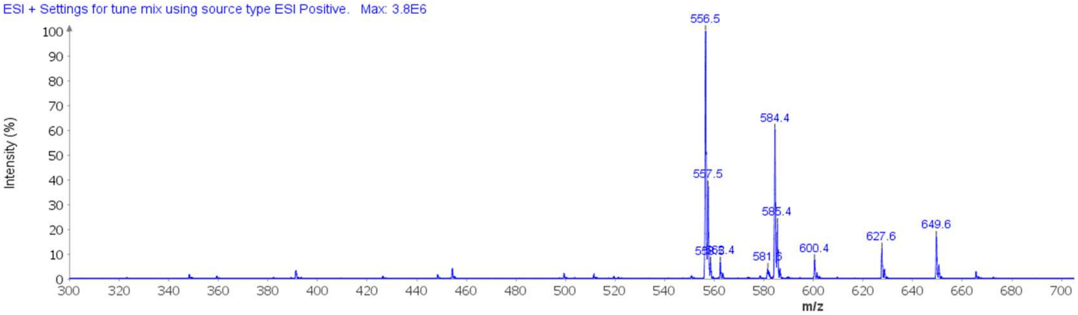

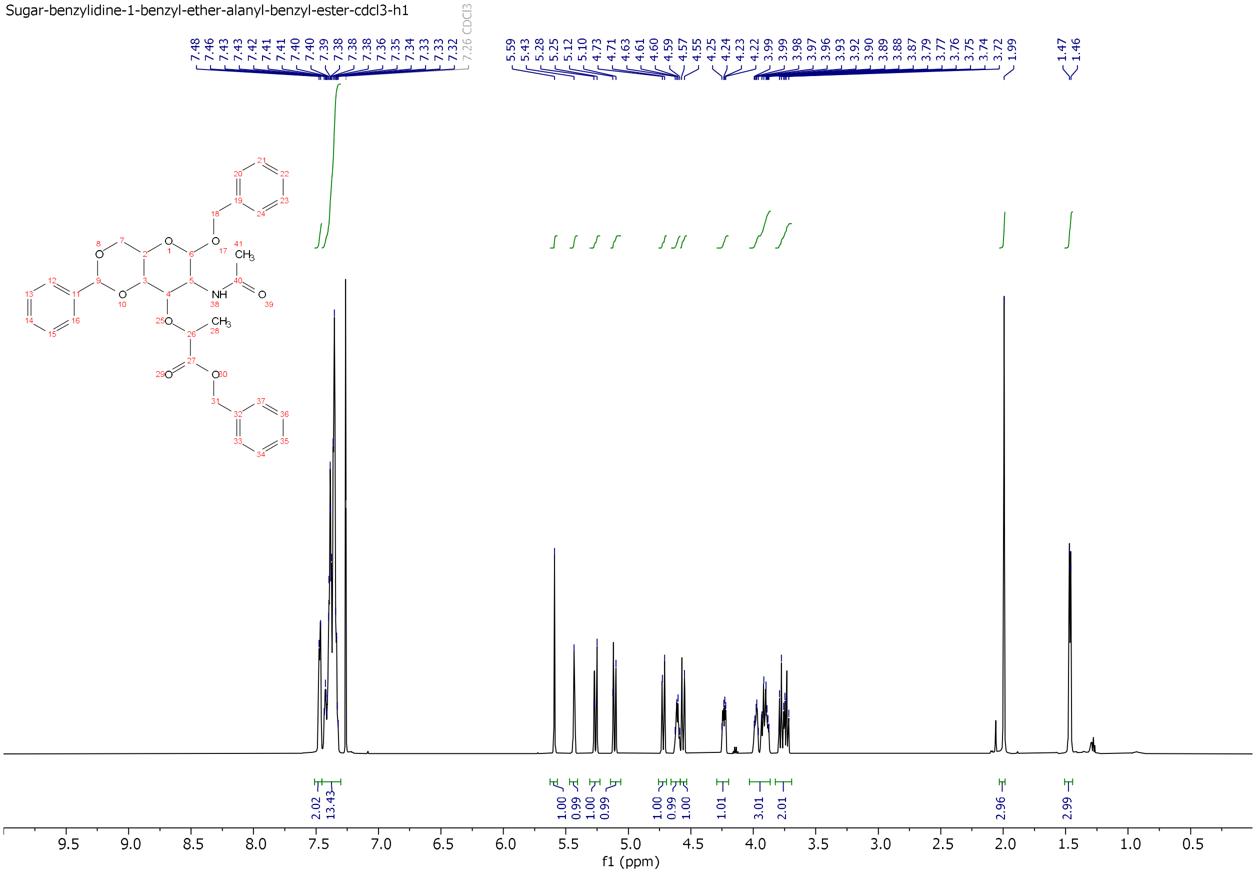

$^1H$ NMR (600 MHz, $cdcl_3$) δ 1.46 (d, $J$=6Hz, 3H), 1.99 (s, 3H), 3.75 (t, $J$=6Hz, 1H), 3.77 (t, $J$=6Hz, 1H), 3.93 (m, 3H), 4.23 (m, 1H), 4.56 (d, $J$=12Hz, 1H), 4.61 (m,1H), 4.72 (d, $J$=12Hz, 1H), 5.11 (d, $J$=12Hz, 1H), 5.26 (d, $J$=12Hz, 1H), 5.43 (brs, 1H), 5.59 (s, 1H), 7.32-7.43 (m, 13H), 7.46 (d, $J$=6Hz, 2H).

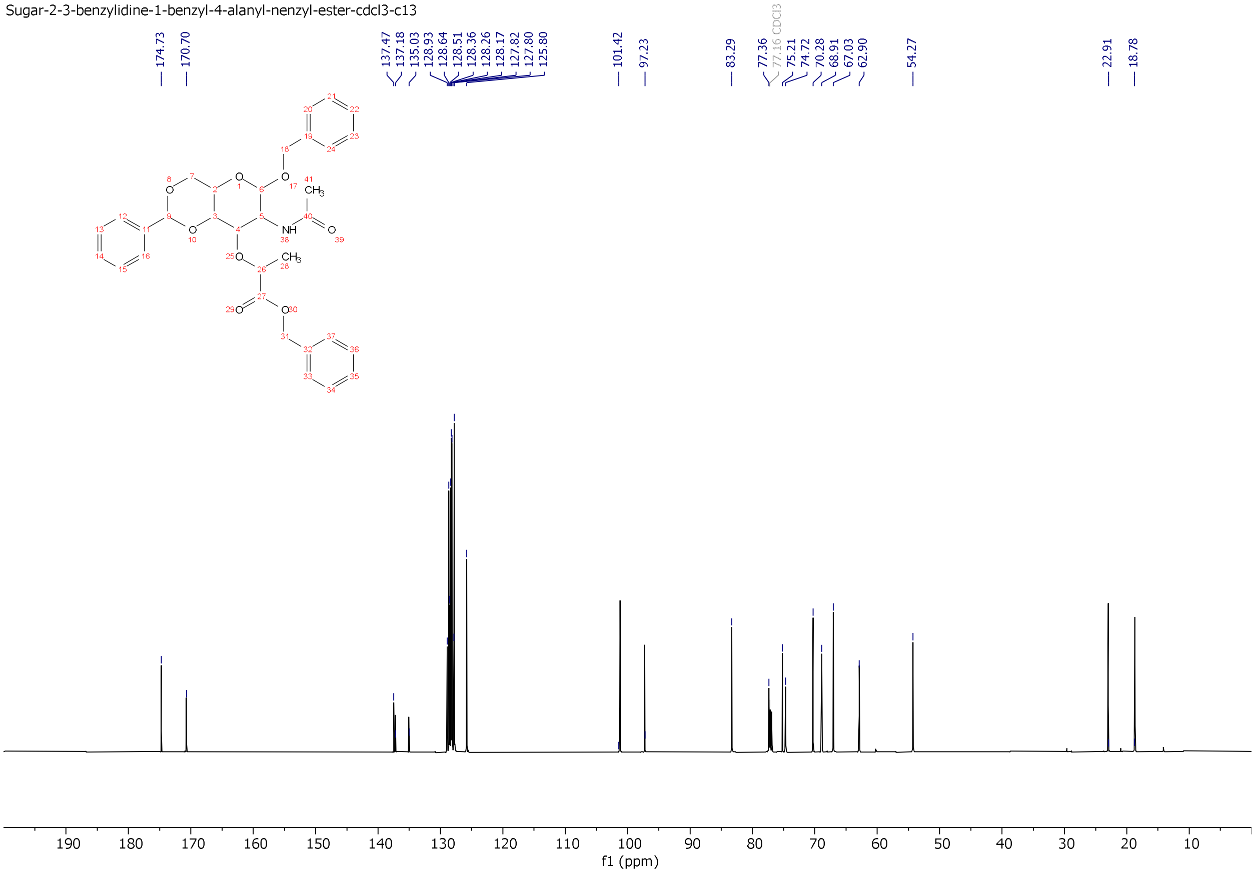

$^{13}C$ NMR (151 MHz, $cdcl_3$) δ 18.7, 22.9, 54.2, 62.9, 67.0, 68.9, 70.2, 74.7, 75.2, 77.3, 83.2, 97.2, 101.4, 125.8, 127.8, 127.8, 128.1, 128.2, 128.3, 128.5, 128.6, 128.9, 135.0, 137.1, 137.4, 170.7, 174.7.

#### Benzylidene deprotection of compound 2.

Benzylidene deprotection was done using established protocol.[2] Briefly, compound **2** was suspended in 60% AcOH and was heated in water bath at 60 $^{o}C$ with stirring for 2h. Completion of the reaction was ensured by Thin Layer chromatography (TLC) and ESI-

MS. Upon completion, 5 mL of water was added, and the reaction mixture was extracted with EtOAc (15mL). The organic layer was separated, dried over $Na_2SO_4$, and concentrated under reduced pressure. The residue was purified by silica gel chromatography eluted with 5% Methanol in ethyl acetate. The homogenous fractions were combined and concentrated in vacuo to obtain compound **3** as a crystalline solid (78%).

ESI-MS: $[M+H]^+$ and $[M+Na]^+$calculated, 474.2 and 496.2; Found 474.4 and 496.4 respectively.

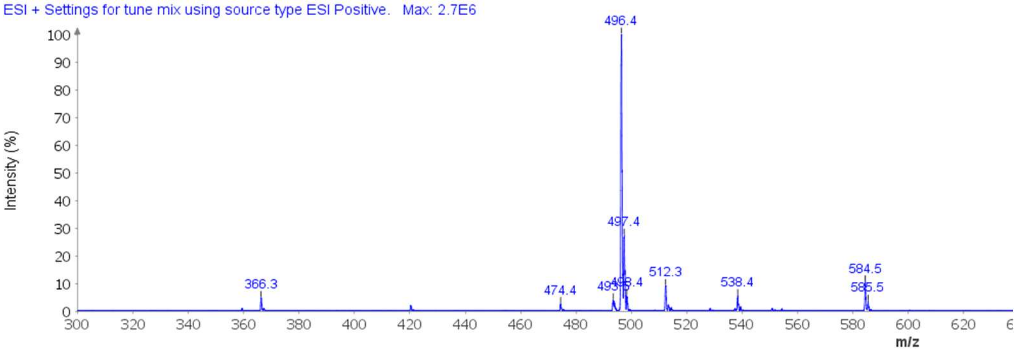

#### Addition of N-[(S)-(2,3,4,5,6-Pentafluorophenoxy)phenoxyphosphinyl]-L-alanine 1-methylethyl ester on C6 of compound 3.

Previously reported protocols with modifications were used to install the phosphoramidate onto C6 of compound **3**. [3] 1 equivalent of compound **3** was dissolved in anhydrous THF and stirred over 1h with 1M tert-butyl magnesium chloride. Then, to the mixture a solution of N-[(S)-(2,3,4,5,6-Pentafluorophenoxy)phenoxyphosphinyl]-L-alanine 1-methylethyl ester (1eq) in anhydrous THF was added slowly and allowed to react over 18h at room temperature. Completion of the reaction was ensured by Thin

Layer chromatography (TLC) and ESI-MS. Next, the reaction was quenched with $NH_4Cl$ upon the addition of 5 mL water. The reaction mixture was extracted with EtOAc (15mL). The organic layer was separated, dried over $Na_2SO_4$, and concentrated under reduced pressure. The residue was purified by silica gel chromatography eluted with 5% Methanol in ethyl acetate. The homogenous fractions were combined and concentrated in vacuo to obtain compound **4** as a crystalline solid (60%).

ESI-MS: $[M+Na]^+$ calculated 765.27; found: 765.2.

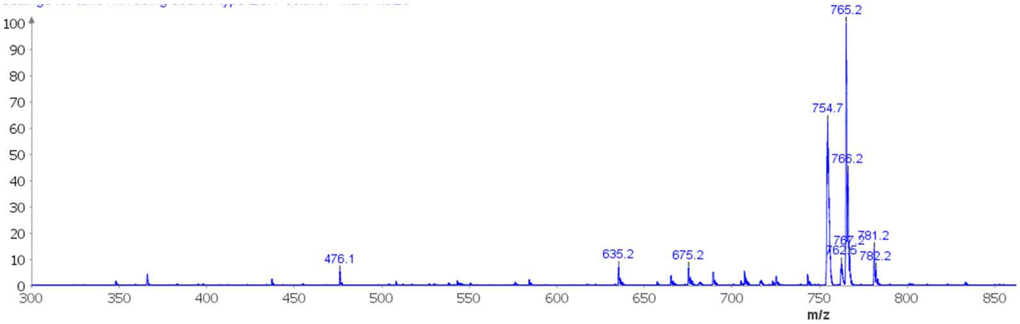

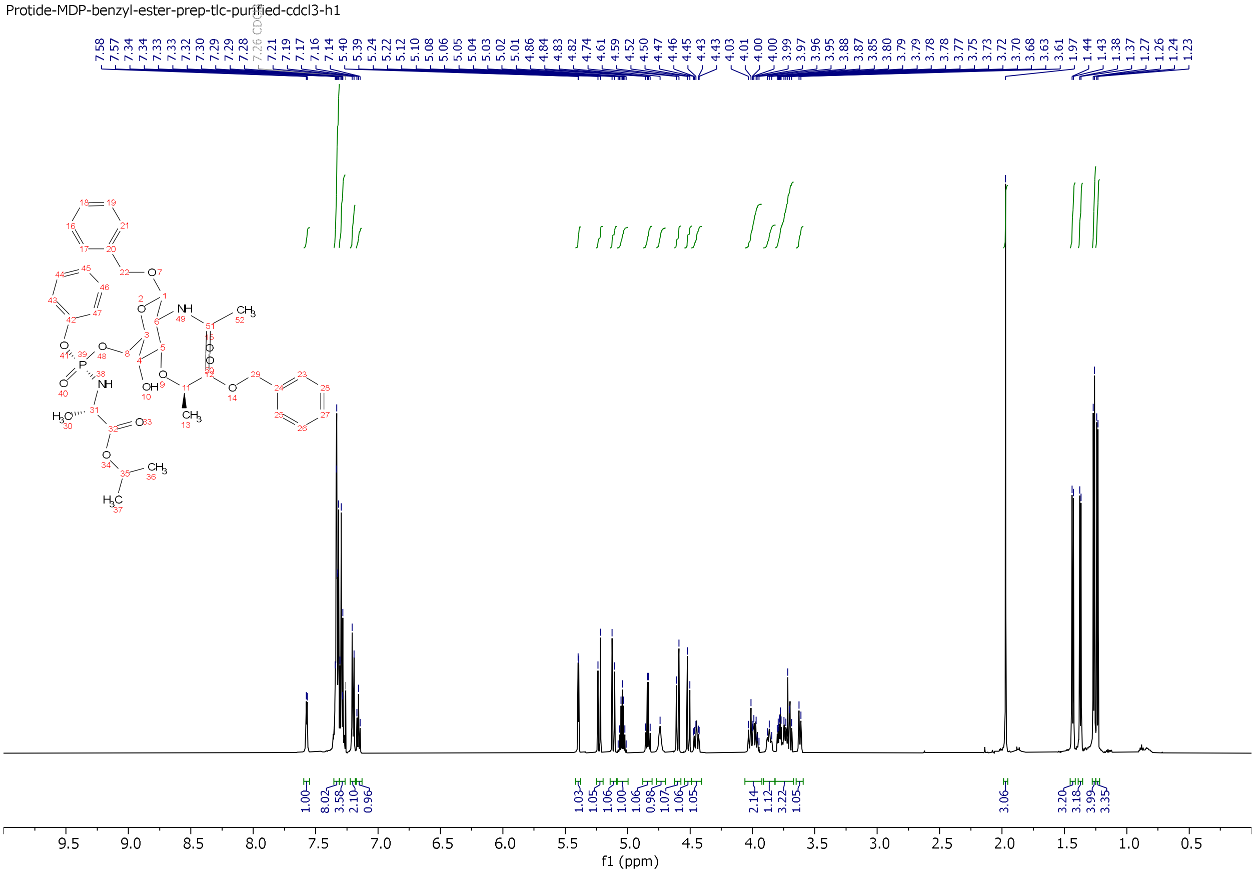

$^{1}H$ NMR (600 MHz, $cdcl_3$) δ 1.23 (d, *J*=6Hz, 3H), 1.26 (d, *J*=6Hz, 3H), 1.37 (d, *J*=6Hz, 3H), 1.43 (d, *J*=6Hz, 3H), 1.97 (s, 3H, $COCH_3$), 3.61 (d, *J*=6Hz, 3H), 3.75 (m, 3H), 3.86 (m, 1H), 3.99 (m, 2H), 4.45 (m, 1H), 4.51 (d, *J*=12Hz, 1H), 4.60 (d, *J*=12Hz, 1H) 4.74 (s, 1H), 4.84 (q, *J*=6Hz, 1H), 5.04 (m, 1H), 5.11 (d, *J*=12Hz, 1H), 5.23 (d, *J*=12Hz, 1H), 5.39 (d, *J*=6Hz, 1H), 7.16 (t, *J*=6Hz, 1H), 7.20 (d, *J*=12Hz, 2H), 7.29 (m, 4H), 7.32-7.35 (m, 8H), 7.58 (brd, *J*=6Hz, 1H).

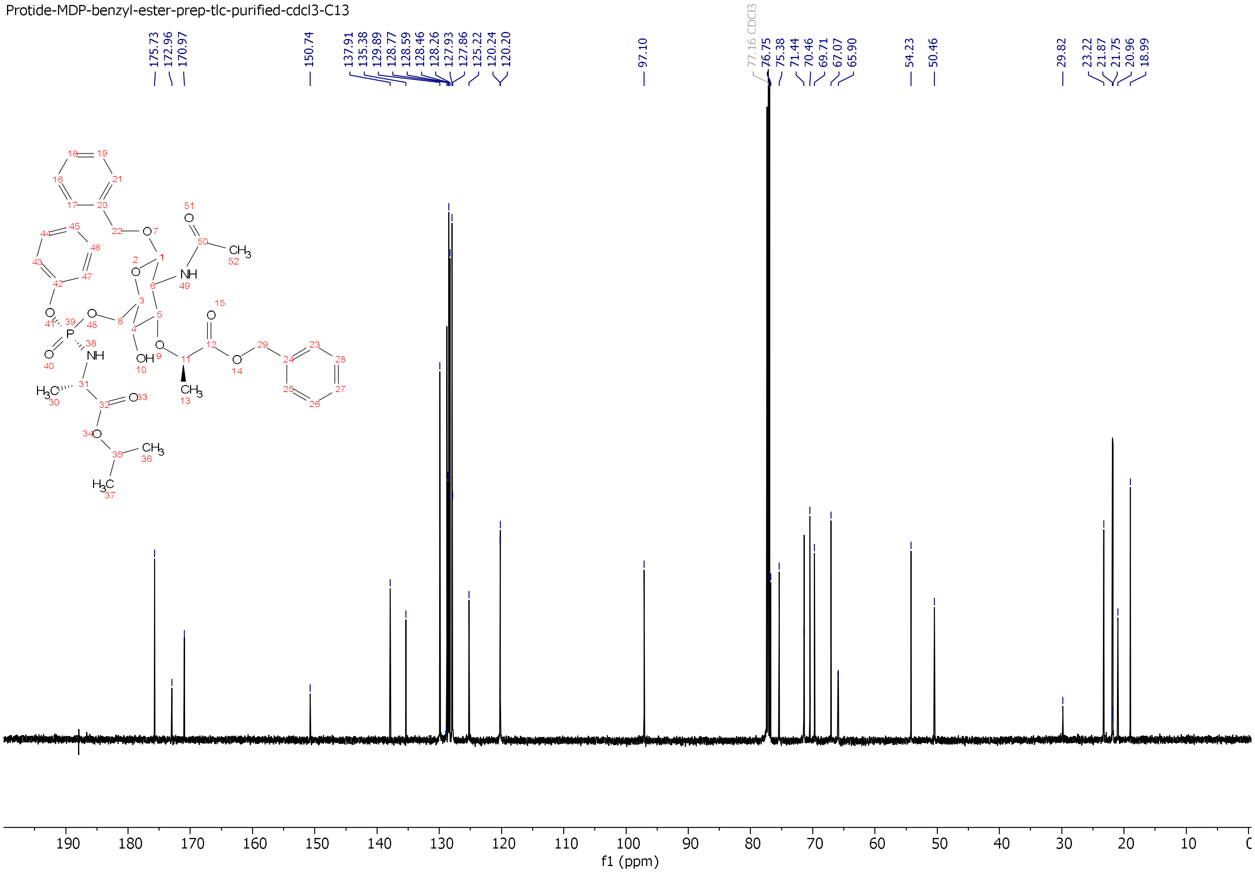

$^{13}C$ NMR (151 MHz, $cdcl_3$) δ 18.9, 20.9, 21.7, 21.8, 23.2, 29.8, 50.4, 54.2, 65.9, 65.9, 67.0, 69.7, 70.4, 71.4, 71.4, 75.3, 76.7, 97.1, 120.2, 120.2, 125.2, 127.8, 127.9, 128.2, 128.4, 128.5, 128.7, 129.8, 135.3, 137.9, 150.7, 150.7, 170.9, 172.9, 172.9, 175.7.

#### Peptide coupling

Prior to peptide coupling, **4** was dissolved in MeOH to which a few drops of AcOH was added along with palladium charcoal and underwent hydrogenation reaction to remove the protecting groups, generating compound **5**.

ESI-MS $[M+Na]^+$ calculated 585.2; observed 585.0.

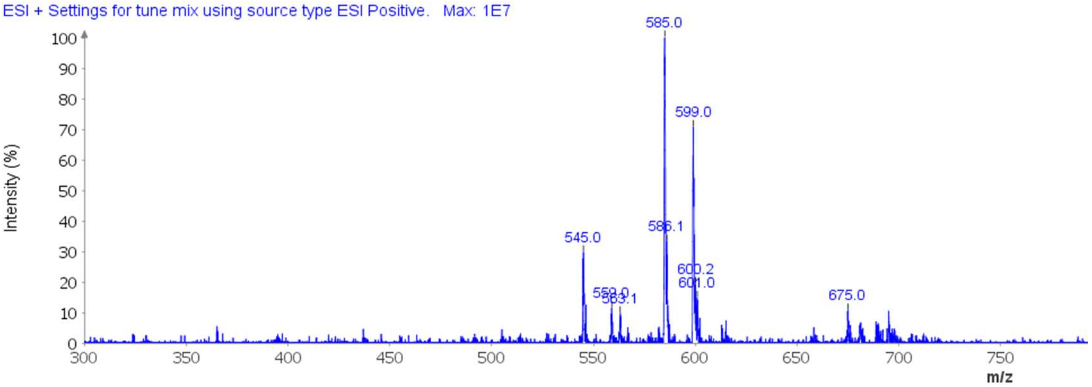

The peptide was synthesized using SPPS as mentioned before. Briefly, Fmoc-D-glutamic acid α-amide 1.1 eq was added to a 25 mL peptide synthesis vessel charged with 2-chlorotrityl chloride resin (1.42 mmol/g loading capacity) and DIEA (4.4 eq) in approximately 5mL of anhydrous (DCM). The resin was shaken for 2h at ambient temperature and washed with MeOH and DCM (thrice, 15 mL each). For removal of the Fmoc protecting group, the resin was shaken with 20% piperidine in DMF (15mL) for 30 min at ambient temperature, then washed as previously mentioned. Next, 5 eq of Fmoc-L-alanine along with 5 eq of oxyma and DIC were added to the resin in DMF (10mL). The resin was shaken for 2h and washed. After Fmoc deprotection of the L-alanine residue. Upon completion of coupling, 3 eq of compound **5** along with 3eq oxyma and DIC were added to the resin in DMF (10mL). The resin was shaken at room temperature for 2 h and washed as previously mentioned to generate the desired **ProMDP6P**. The compound was cleaved off resin using a mixture of 20% HFIP in DCM. The product was purified by HPLC as previously mentioned.

ESI-MS $[M+H]^+$: calculated 762.2 observed: 762.0

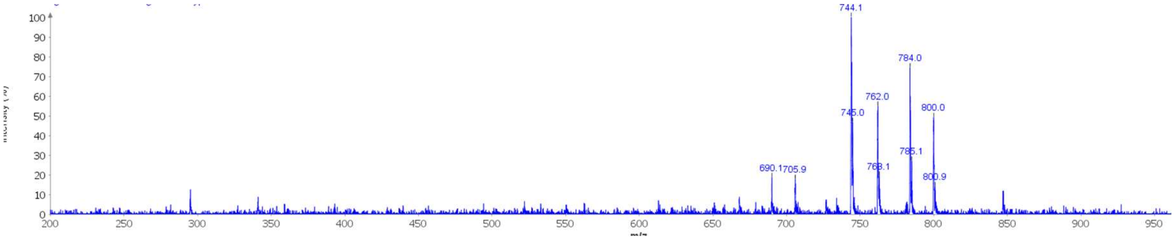

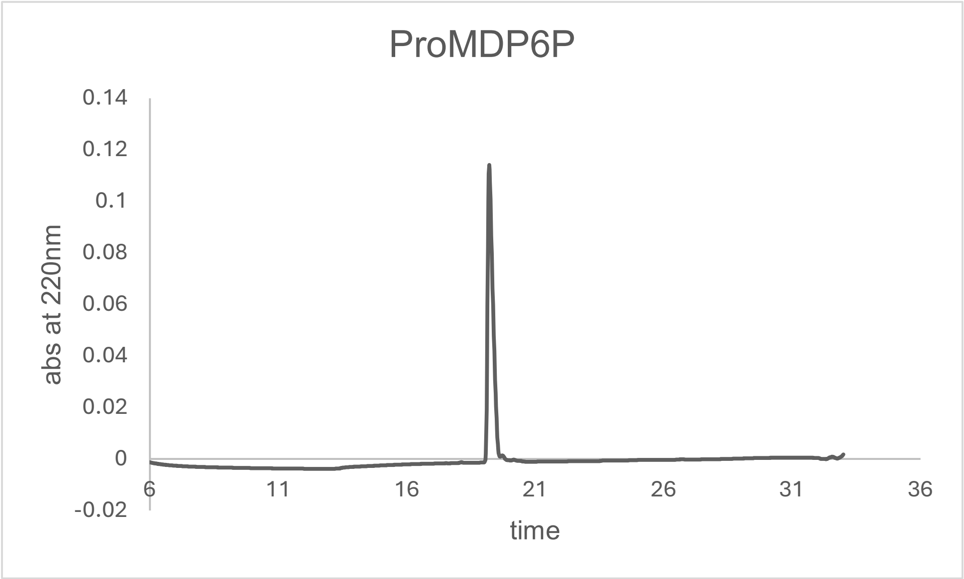

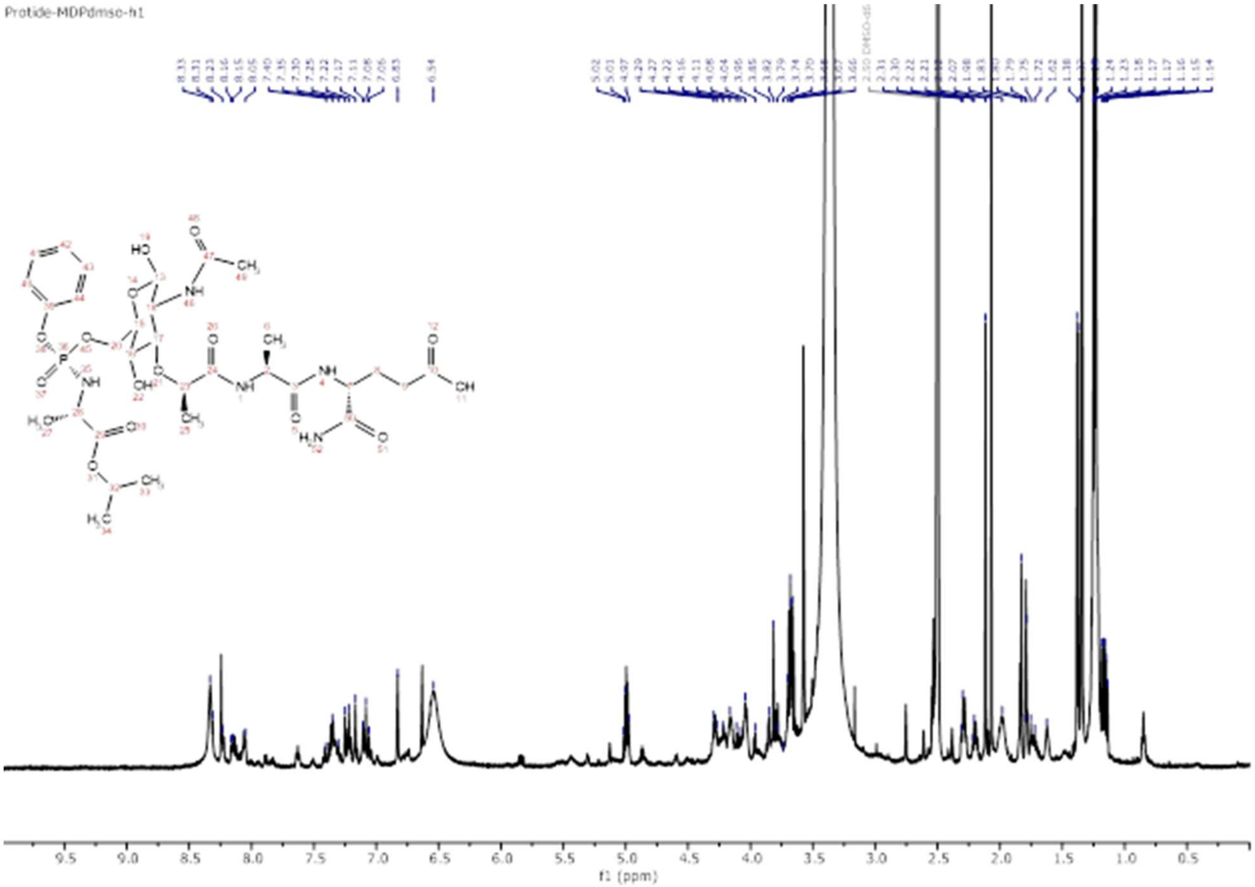

The final compound was characterized by $^1H$ NMR by partially defining functional groups such as N-acetyl, Isopropyl -ester.

### Scheme S2. Synthesis of AcMDP, ValMDP, $ValMDP_{(OH)2}$, HepMDP

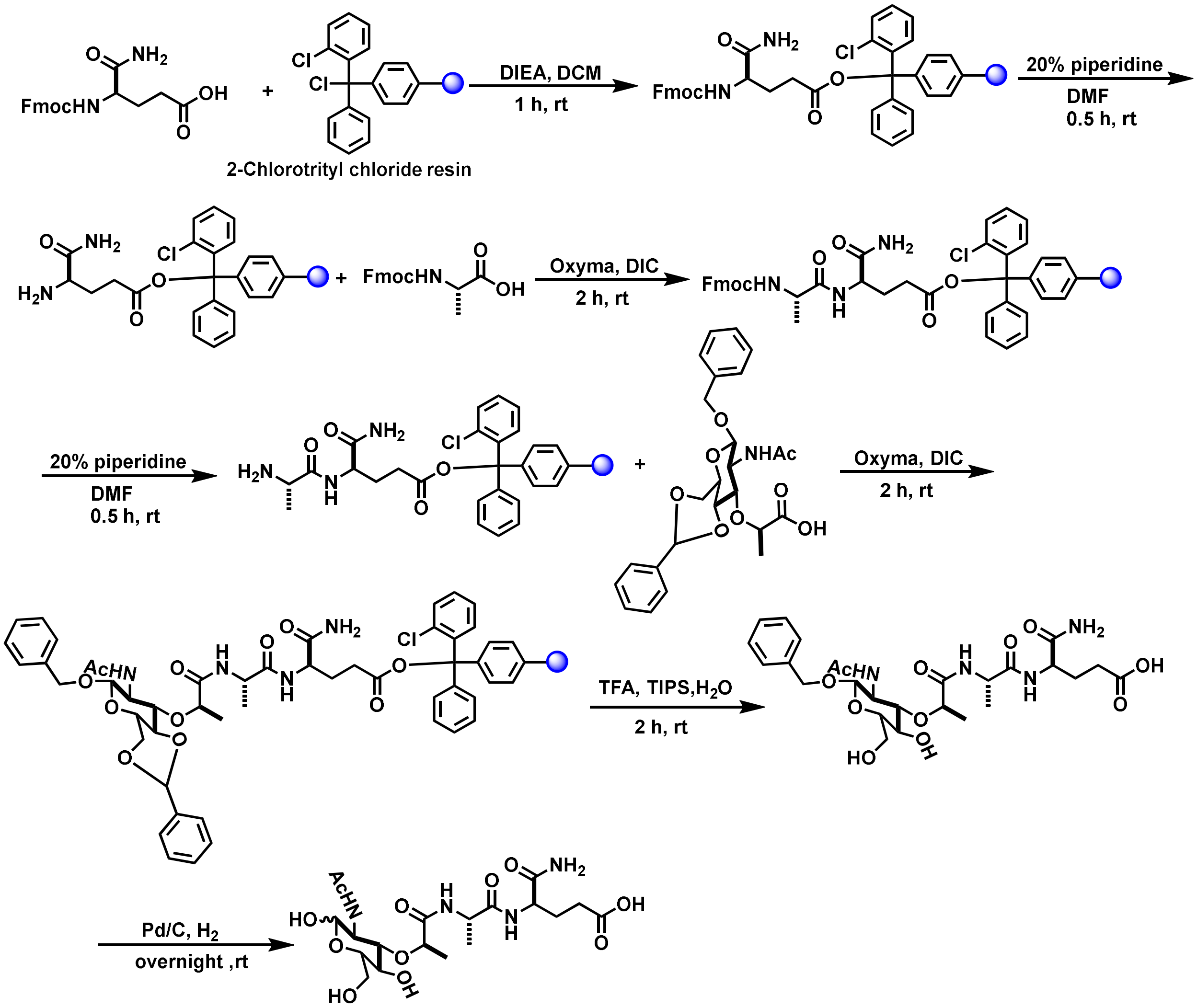

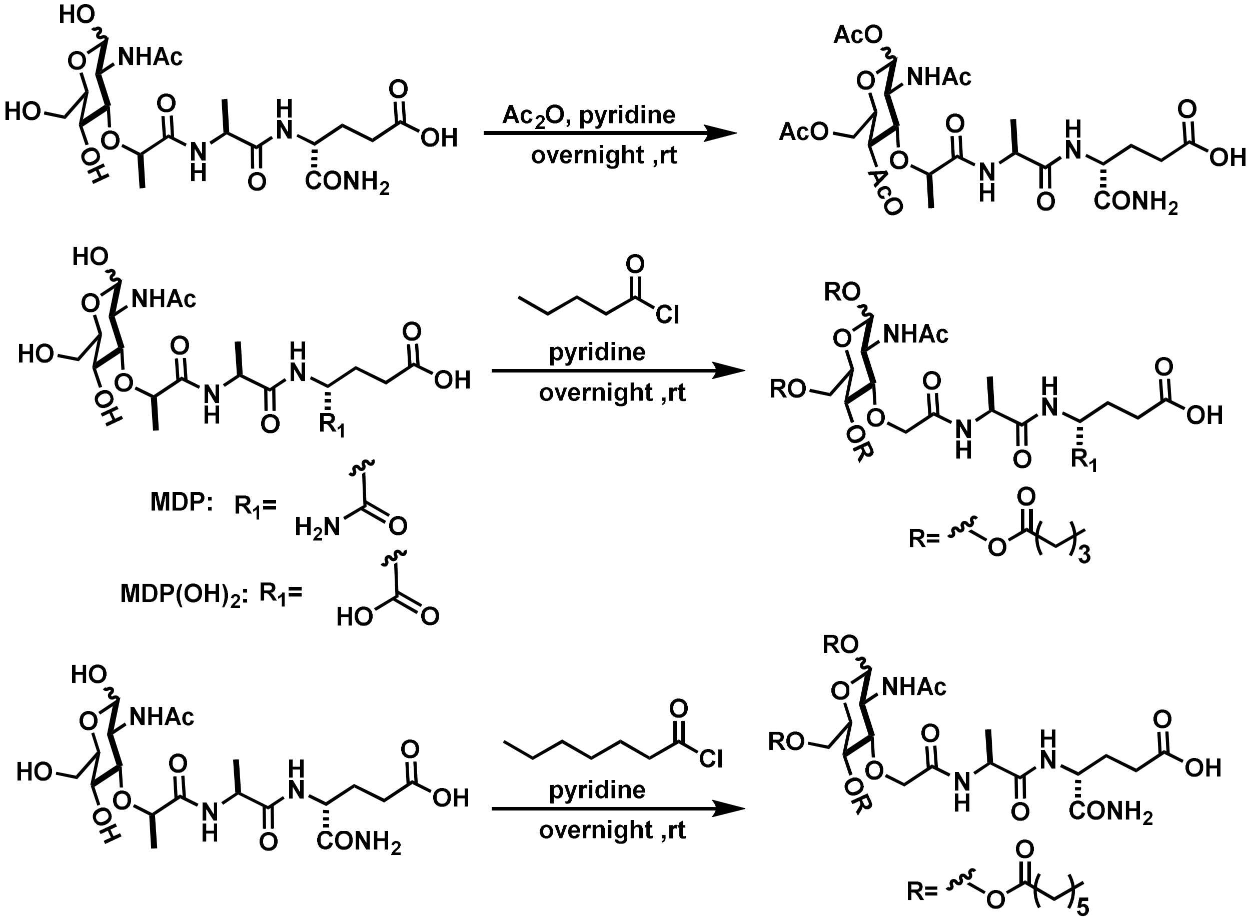

**AcMDP**, **ValMDP**, **ValMDP$_{(OH)2}$** **HepMDP** were synthesized using SPPS with modification performed in solution phase. Briefly, Fmoc-D-glutamic acid α-amide or Fmoc-D-glutamic acid α-O-tertbutyl ester (for **ValMDP$_{(OH)2}$**) 1.1 eq was added to a 25 mL peptide synthesis vessel charged with 2-chlorotrityl chloride resin (1.42 mmol/g loading capacity) and DIEA (4.4 eq) in approximately 5mL of anhydrous (DCM). The resin was shaken for 2 h at ambient temperature and washed with MeOH and DCM (thrice, 15 mL each). For removal of the Fmoc protecting group, the resin was shaken with 20% piperidine in DMF (15mL) for 30 min at ambient temperature, then washed as previously mentioned. Next, 5 eq of Fmoc-L-alanine along with 5 eq of oxyma and DIC were added to the resin in DMF (10mL). The resin was shaken for 2h and washed. After Fmoc deprotection of the L-alanine residue. Upon completion of coupling, 3 eq of Ac-α-benzyl-4,6-O-benzylidene-muramic acid along with 3eq oxyma and DIC were added to the resin in DMF (10mL). The resin was washed as before and added to a solution of TFA/$H_2O$/TIPS (95:2.5:2.5, v/v/v) with shaking for 2 h at ambient temperature. The resin was separated by filtration, and the resulting solution was concentrated *in vacuo* and triturated with cold diethyl ether, affording the isolation of benzyl ether protected MDP which was deprotected via palladium on charcoal hydrogenation reaction overnight. To generate, acetyl, valeryl, heptanoyl MDP excess of acetic anhydride, valeroyl chloride, and Heptanoyl chloride were stirred with MDP in pyridine overnight at room temperature. The compounds were purified by preparative HPLC as mentioned previously.

**AcMDP**

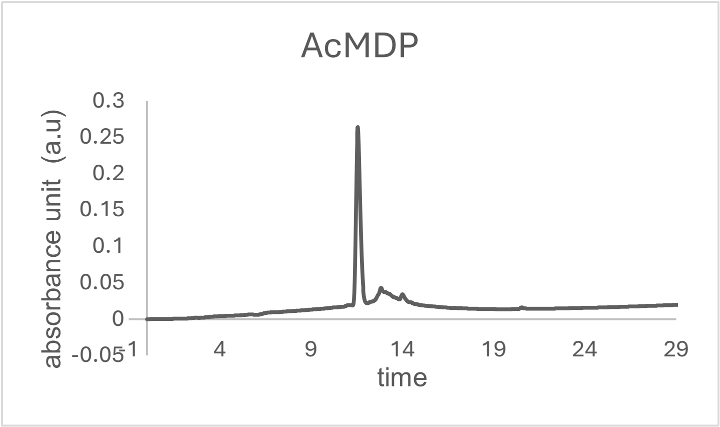

HRMS[M + $Na^+$] calculated: 641.2277 observed: 641.2313

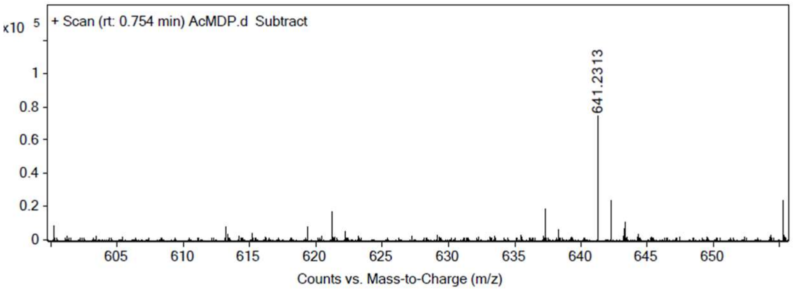

#### ValMDP

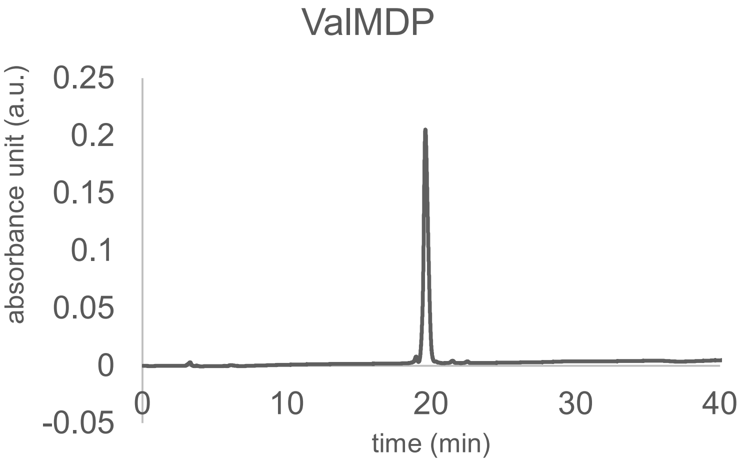

HRMS$[M + H^+]$ calculated: 745.3866 observed: 745.3886

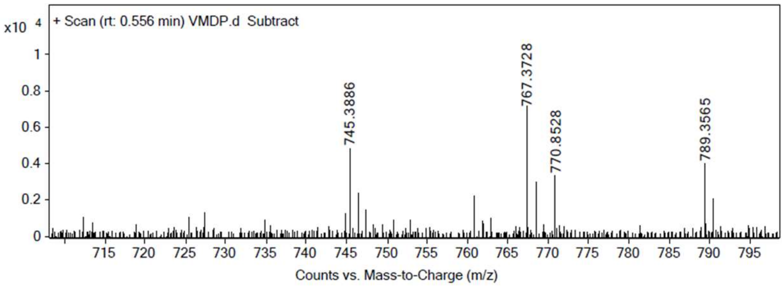

#### ValMDP$_{(OH)2}$

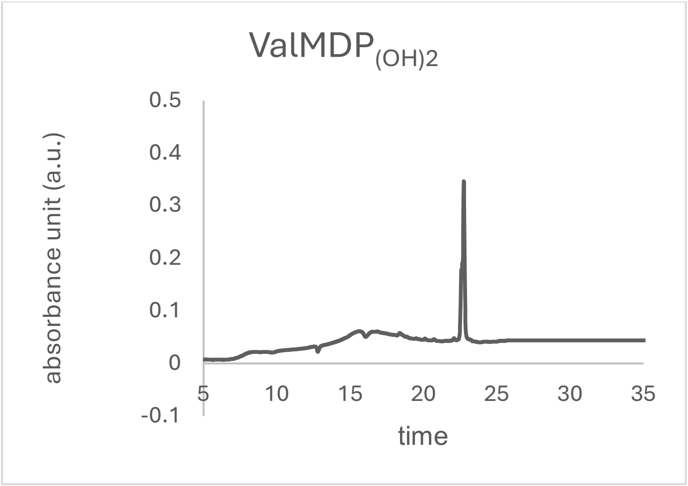

HRMS[M + $Na^{+}$] calculated: 768.3526 observed: 768.3573

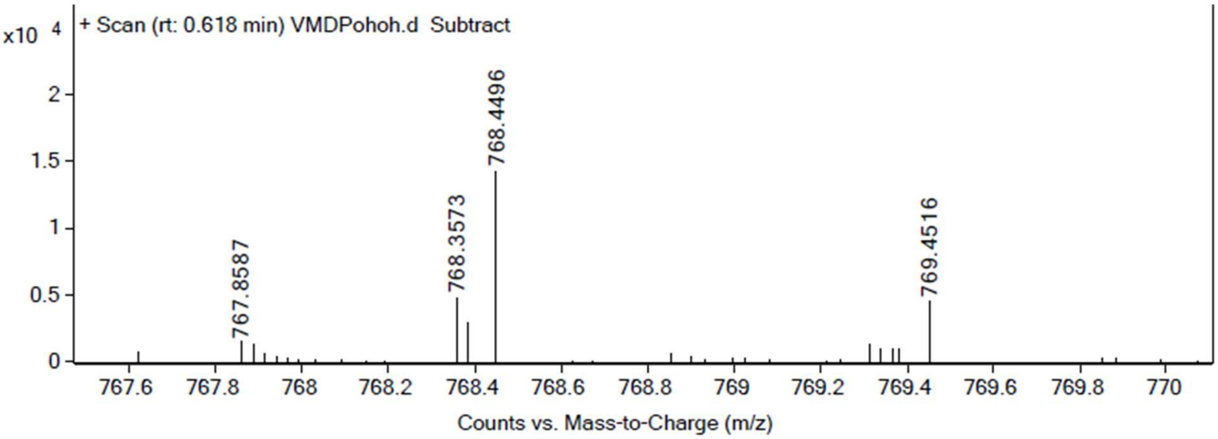

**HepMDP**

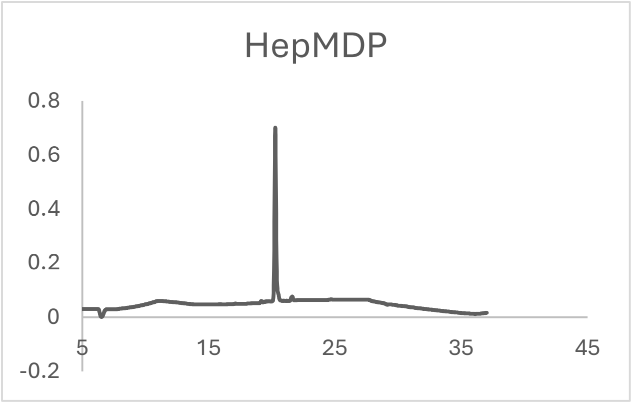

HRMS[M + $H^+$] calculated: 829.481 observed: 829.4864

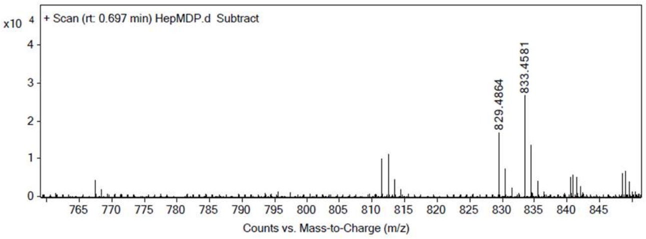

**Scheme S3. Synthesis of ValMDP$_{(OMe)2}$ and HepMDP$_{(OMe)2}$**

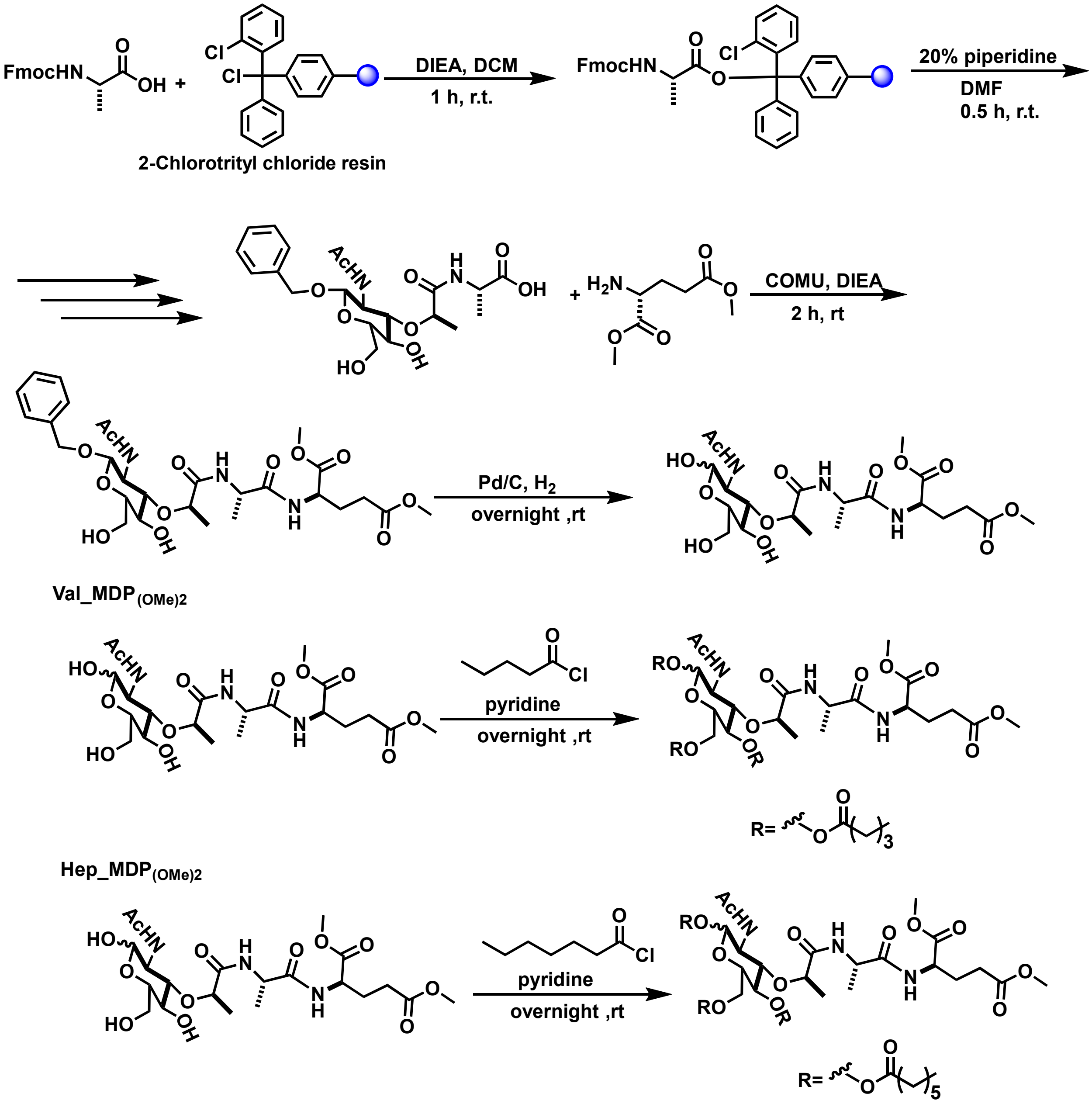

These analogues were synthesized using SPPS with modifications performed in solution phase. Briefly, Fmoc-L-alanine 1.1 eq was added to a 25 mL peptide synthesis vessel charged with 2-chlorotrityl chloride resin (1.42 mmol/g loading capacity) and DIEA (4.4 eq) in approximately 5mL of anhydrous (DCM). The resin was shaken for 2 h at ambient temperature and washed with MeOH and DCM (thrice, 15 mL each). For removal of the

Fmoc protecting group, the resin was shaken with 20% piperidine in DMF (15mL) for 30 min at ambient temperature, then washed as previously mentioned. After Fmoc deprotection of the L-alanine residue, 3 eq of Ac-α-benzyl-4,6-O-benzylidene-muramic acid along with 3eq oxyma and DIC were added to the resin in DMF (10mL). The resin was washed as before and added to a solution of TFA/$H_2O$/TIPS (95:2.5:2.5, v/v/v) with shaking for 2 h at ambient temperature. The resin was separated by filtration, and the resulting solution was concentrated *in vacuo* and triturated with cold ether, affording the isolation of benzyl ether protected glycopeptide. The benzyl ether protecting group was hydrogenated as described previously. For conjugation of the valeryl group and heptanoyl group on the hydroxyl group, the peptide was treated with excess of either valeroyl chloride or heptanoyl chloride in pyridine overnight. The peracylated peptides were obtained after cold ether wash. They were concentrated in vacuo and reacted with 3eq of D-glutamic acid-dimethyl ester along with 3 eq COMU and 6eq DIEA in DMF. The solutions were concentrated *in vacuo* and triturated with cold ether, affording the isolation of the glycopeptides. Next, the peptides were purified by preparative HPLC as previously mentioned.

**$ValMDP_{(ome)2}$**

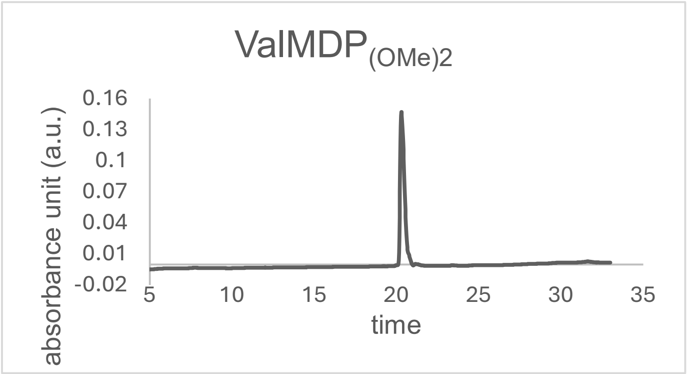

HRMS[M + $H^+$] calculated: 774.4019 observed: 774.4034

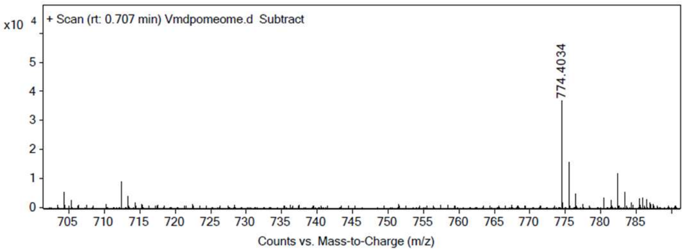

**$HepMDP_{(ome)2}$**

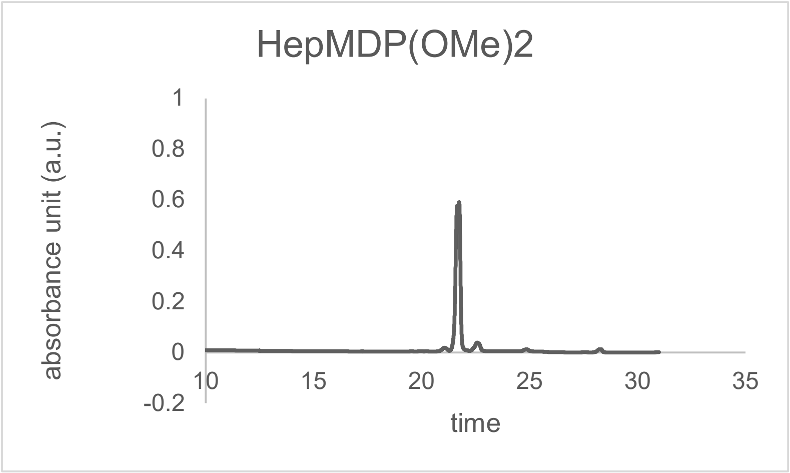

HRMS$[M + H^+]$ calculated: 858.4958 observed: 858.5007$[M + Na^+]$ 880.4861

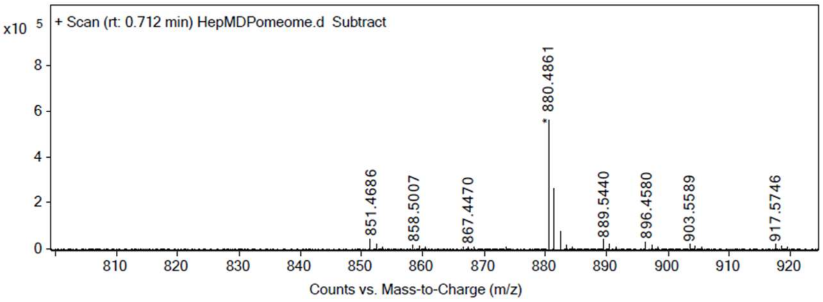

#### Synthesis of $MTP_{bis}$ and $AcMTP_{bis}$

These analogues were synthesized using SPPS with modifications performed in solution phase. Briefly, Fmoc-L-cysteine(trt) 1.1 eq was added to a 25 mL peptide synthesis vessel charged with 2-chlorotrityl chloride resin (1.42 mmol/g loading capacity) and DIEA (4.4 eq) in approximately 5mL of anhydrous (DCM). The resin was shaken for 2 h at ambient temperature and washed with MeOH and DCM (thrice, 15 mL each). For removal of the Fmoc protecting group, the resin was shaken with 20% piperidine in DMF (15mL) for 30 min at ambient temperature, then washed as previously mentioned. Next, 5 eq of Fmoc-D-glutamic acid α-amide along with 5 eq of oxyma and DIC were added to the resin in DMF (10mL). The resin was shaken for 2h and washed. Next, the Fmoc group was removed, and the resin was washed as mentioned previously. Next, 5 eq of Fmoc-L-alanine along with 5 eq of oxyma and DIC were added to the resin in DMF (10mL). The resin was shaken for 2h and washed. After Fmoc deprotection of the L-alanine residue, 3 eq of muramic acid along with 3eq oxyma and DIC were added to the resin in DMF (10mL). This coupling step was repeated once more to ensure complete coupling as assessed by ninhydrin testing. The resin was washed as before. The resin was split into two batches. To the first batch, acetylation was performed on resin using excess acetic anhydride in pyridine overnight. After acetylation, both batches were treated with a solution of TFA/$H_2O$/TIPS (95:2.5:2.5, v/v/v) with shaking for 2 h at ambient temperature. The resin was separated by filtration, and the resulting solution was concentrated *in vacuo* and triturated with cold ether, affording the isolation of these glycopeptides. To synthesize the dimers, 2 eq of 4,4-Bis(bromomethyl)biphenyl was dissolved in a $N_2$ degassed solution of $H_2O$:$CH_3CN$ (1:1 v/v) and mixed with 4 eq of the crude cysteine peptides. Thioether bond formation between the peptide and the linker was brought about by the addition of $N_2$ degassed 0.5M $NH_4HCO_3$ (pH 8.5) to a final concentration of 50mM. The reactions were allowed to stir for 4h under $N_2$ gas at room temperature. The final products ($\textbf{MTP}_{\textbf{bis}}$ or $\textbf{AcMTP}_{\textbf{bis}}$) were concentrated in vacuo. Next, the compound was isolated under vacuo, and was further purified by preparative HPLC as previously mentioned.

##### $\textbf{MTP}_{\textbf{bis}}$

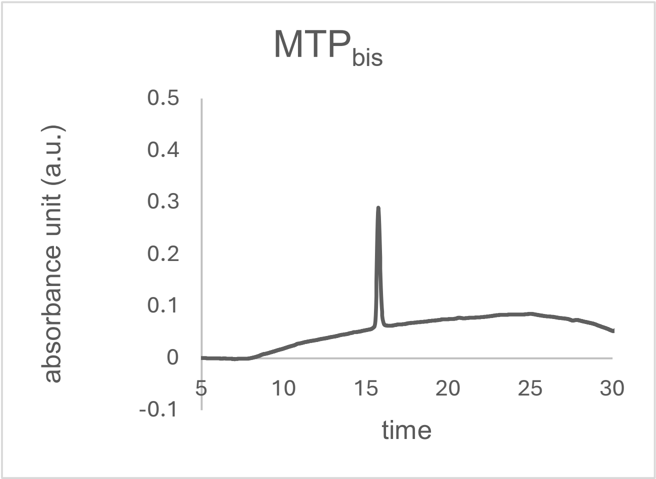

Maldi-MS [M + $K^+$] calculated:1379.442 observed:1380.356

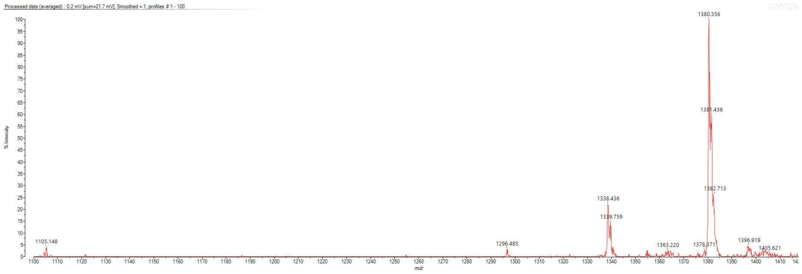

#### $AcMTP_{bis}$

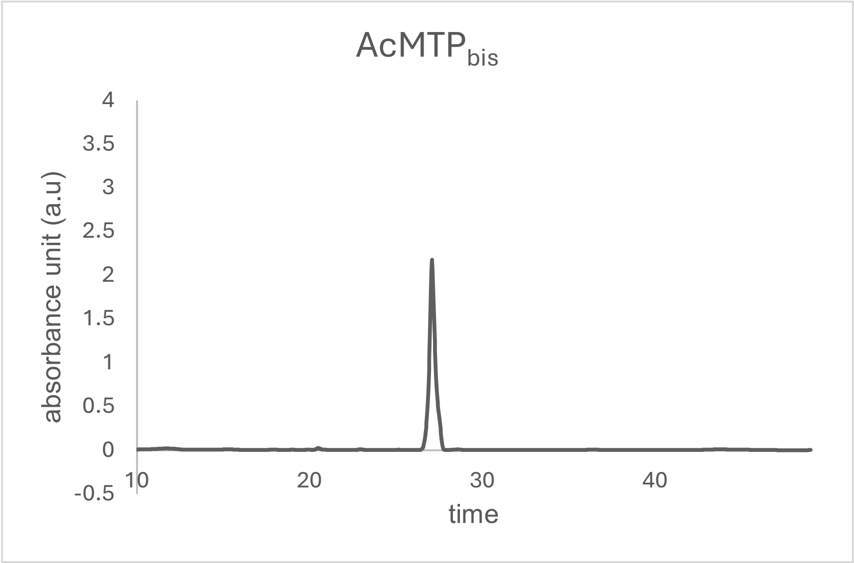

Maldi-MS $[M + K^+]$ calculated: 1631.51,observed:1633.082

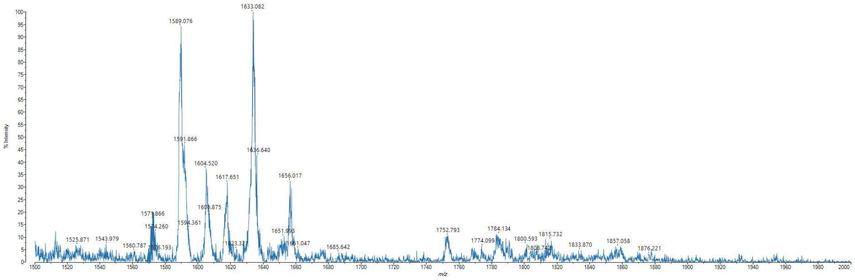

### Scheme S4. Synthesis of Rom and AcRom

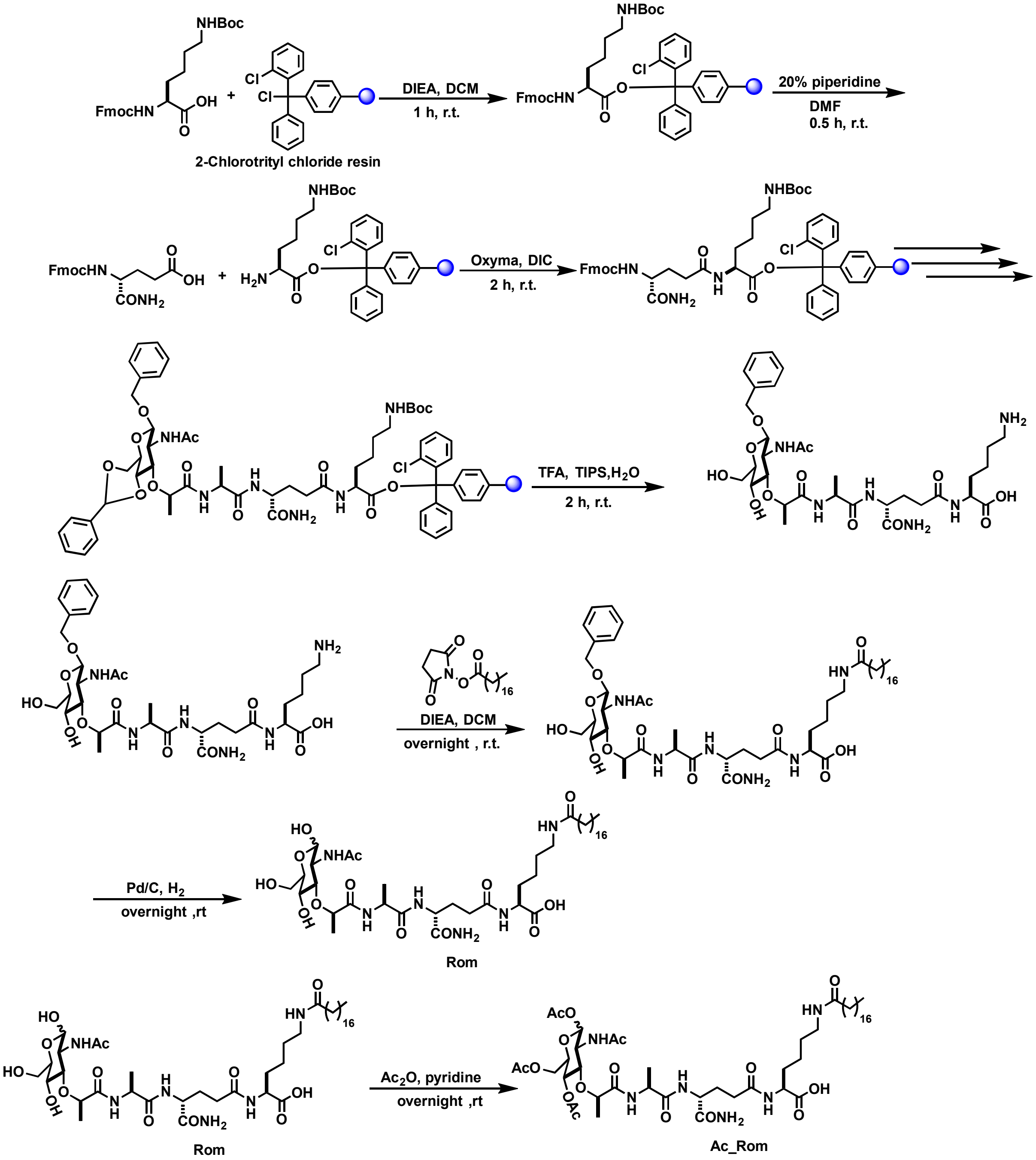

These analogues were synthesized using SPPS with modifications performed in the solution phase. Briefly, Fmoc-L-Lysine(Boc) 1.1 eq was added to a 25 mL peptide synthesis vessel charged with 2-chlorotrityl chloride resin (1.42 mmol/g loading capacity)

and DIEA (4.4 eq) in approximately 5mL of anhydrous (DCM). The resin was shaken for 2 h at ambient temperature and washed with MeOH and DCM (thrice, 15 mL each). For removal of the Fmoc protecting group, the resin was shaken with 20% piperidine in DMF (15mL) for 30 min at ambient temperature, then washed as previously mentioned. Next, 5 eq of Fmoc-D-glutamic acid α-amide along with 5 eq of oxyma and DIC were added to the resin in DMF (10mL). The resin was shaken for 2h and washed. Next, the Fmoc group was removed, and the resin was washed as mentioned previously. Next, 5 eq of Fmoc-L-alanine along with 5 eq of oxyma and DIC were added to the resin in DMF (10mL). The resin was shaken for 2h and washed. After Fmoc deprotection of the L-alanine residue, 3 eq of Ac-α-benzyl-4,6-O-benzylidene-muramic acid along with 3eq oxyma and DIC were added to the resin in DMF (10mL). The resin was washed as before and added to a solution of TFA/$H_2O$/TIPS (95:2.5:2.5, v/v/v) with shaking for 2 h at ambient temperature. The resin was separated by filtration, and the resulting solution was concentrated *in vacuo* and triturated with cold diethyl ether, affording the isolation of benzyl ether protected glycopeptide. To the resulting compound, 3 eq of DIEA was added in DMF along with 1.3 eq of stearic acid *N*-hydroxy succinimide. The reaction was stirred overnight. The benzyl ether romurtide was dissolved in MeOH and was stirred with palladium on charcoal overnight under $H_2$ for hydrogenation. Next, the compound was isolated under vacuo, and romurtide was further purified by preparative HPLC as previously mentioned. To generate acetylated romurtide (**AcRom**), crude romurtide was dissolved in a mixture containing excess acetic anhydride in pyridine and was allowed to stir overnight at room temperature. The resulting peracetylated product was concentrated in vacuo and purified by preparative HPLC as mentioned previously.

### Rom

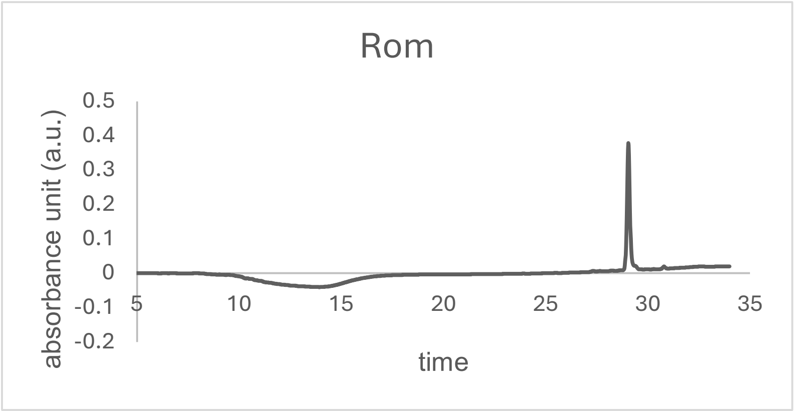

HRMS$[M + H^+]$ calculated:887.5700, observed: 887.5709

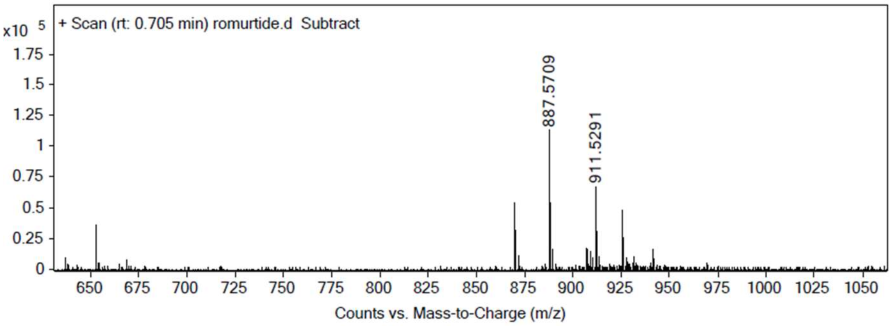

### AcRom

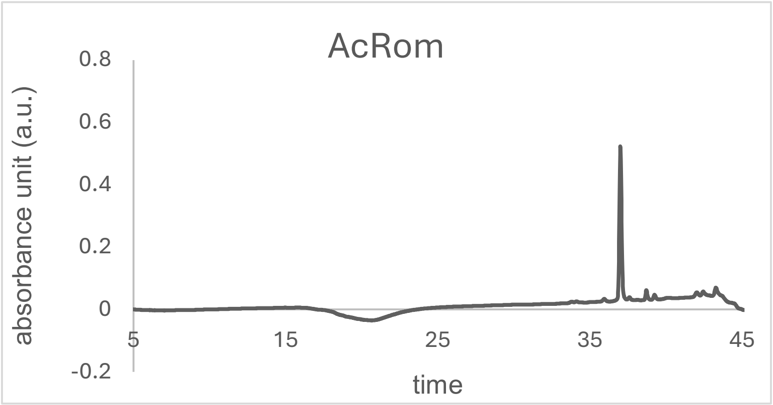

HRMS$[M + H^+]$ calculated: 1013.6017 observed: 1013.6057

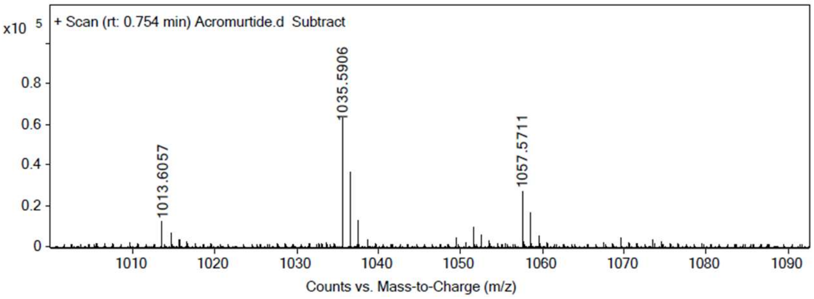
